# A microfluidic stiffness gradient hydrogel maps cancer cell invasion across tumor-relevant mechanics

**DOI:** 10.64898/2026.12.04.771538

**Authors:** Martin Kiwanuka, Avery Rui Sun, Hui Ting Ong, Shashaank Abhinav Venkatesh, Jyothsna Vasudevan, Juliet Nagawa, Hepi H. Susapto, Ji Hoon Jeong, Jonathan F. E. Bodenschatz, Senne Seneca, Samuel Maher, Yu Suk Choi, Jin Zhu, Yongsung Hwang, Khoon S. Lim, Andrea Pavesi, Jennifer L. Young

## Abstract

The tumor microenvironment exhibits spatially heterogeneous extracellular matrix mechanics, yet most three-dimensional *in vitro* models use hydrogels of discrete stiffness. Here, photopatterning gelatin methacryloyl (GelMA) within a microfluidic device generates a continuous stiffness gradient spanning *E ≈* 0.5-18 kPa and enables spatially resolved analysis of cancer cell invasion. Cells seeded along the gel interface invade perpendicular to the gradient into regions of defined local stiffness. MDA-MB-231 breast and HCT116 colorectal cancer cells show greater invasion in stiffer regions, while CAL-27 tongue cancer cells display a non-monotonic invasion profile and MCF-7 breast cancer cells remain largely non-invasive. In MDA-MB-231 cells, single-cell mapping reveals a peak in YAP nuclear localization near 16 kPa and elevated Lamin A/C abundance among deeply invading cells. Bulk RNA sequencing across uniform soft, intermediate, and stiff hydrogels identifies non-linear stiffness-associated differences in metabolic transcriptional programs. Within the gradient, the mitochondrial enzymes PDHA1 and MECR increase in abundance toward the stiffest regions, including among cells invading beyond 400 µm. Thus, this microfluidic stiffness gradient platform resolves cell line-specific invasion and molecular responses across tumor-relevant matrix mechanics that are not readily captured using hydrogels of discrete stiffness.

## 1 Introduction

Cancer metastasis accounts for the majority of cancer-related deaths and involves tumor cells invading the surrounding extracellular matrix (ECM), entering the vasculature, and disseminating to distant tissues. [1–4] Beyond providing biochemical signals, ECM mechanics regulate cell adhesion, force transmission, survival, and migration. [5–7] Many solid tumors contain regions that are stiffer than their healthy tissue counterparts, [8–10], and increased ECM stiffness can enhance integrin engagement, focal adhesion maturation, actomyosin contractility, and mechanotransduction. [11–13] However, tumor stiffness is not spatially uniform. Localized collagen deposition, fiber alignment, enzymatic crosslinking, and stromal cell contractility generate microscale mechanical heterogeneity within tumors. [8, 14–16] In breast cancer, stromal remodeling produces mechanically reinforced regions at tumor-stroma interfaces, while atomic force microscopy of human biopsies reveals broad cell-scale stiffness distributions. [8, 17, 18] Thus, invading cells encounter spatially varying mechanics rather than a single characteristic stiffness.

Cancer cells adapt their mode of invasion into confining, three-dimensional (3D) spaces, adopting adhesion-dependent, protease-dependent, or contractility-driven behaviors. [19–22] This migration plasticity enables cells to navigate variations in matrix stiffness, mesh network, or degradability. These responses involve mechanotransduction through integrins, the actomyosin cytoskeleton, and transcriptional regulators including YAP/TAZ. [23–27] Mechanical forces are also transmitted to the nucleus through the linker of nucleoskeleton and cytoskeleton (LINC) complex, implicating nuclear deformation and lamina composition in confined migration. [28–31] Spatial mechanical heterogeneity may therefore produce local, non-linear invasion phenotypes that are obscured in uniform matrices.

Most *in vitro* models nevertheless compare cells cultured on two-dimensional (2D) substrates or within individual 3D hydrogels of discrete stiffness. Although these systems have established key stiffness-sensitive signaling pathways, they do not expose cells to the continuous range of mechanical environments cancer cells might encounter in the tumor microenvironment (TME). [23, 24, 32–34] To this end, stiffness gradient hydrogels have been generated to produce a range of mechanics using photopolymerization, physical crosslinking, layered casting, and controlled precursor delivery. [35–43] Microfluidic platforms have also been developed to investigate stiffness-dependent cell invasion into granular hydrogels. [44] However, platforms that combine continuous tumor-relevant mechanics with 3D cell invasion from a defined interface and whole-device optical analysis remain limited.

Here, photopatterning is used to generate a gelatin methacryloyl (GelMA) stiffness gradient hydrogel spanning tumor-relevant elastic moduli within a commercially available microfluidic device. Cells seeded along the gel interface invade orthogonally to the stiffness gradient, allowing invasion at different local stiffnesses to be compared within the same sample. This design complements platforms that compare discrete stiffnesses across separate samples and larger gradient hydrogels that are less readily compatible with whole-gradient confocal imaging.

Across four cancer cell lines, the platform identifies cell line-specific and non-linear associations between local stiffness and invasion. Single-cell mapping of YAP, Lamin A/C, PDHA1, and MECR, together with bulk RNA sequencing, further reveals spatial associations among matrix mechanics, mechanotransduction, nuclear morphology, and metabolic protein abundance. These findings establish the platform as a spatial tool for resolving heterogeneous invasive states across continuous mechanical environments.

## 2 Materials and Methods

### 2.1 Synthesis of GelMA

Gelatin methacryloyl (GelMA) with a high degree of methacrylation (nominal DoM ≈80%; **Figure S1**) was synthesized following established protocols. [45–47] Briefly, 10 g of gelatin (Type A, 300 bloom, porcine skin, Sigma Aldrich) was dissolved in 100 mL of phosphate-buffered saline (PBS; 1st Base; #BUF-2040-10X4L) at 60°C under continuous magnetic stirring for 1 h until complete dissolution. Methacrylic anhydride (20 mL; Sigma-Aldrich) was then added dropwise under vigorous stirring, and the reaction was allowed to proceed for 2 h at 60°C, protected from light. To slow down the methacrylation process, 100 mL of preheated PBS (60°C) was added, and the mixture was stirred for an additional 30 min. The resulting GelMA solution was subsequently transferred into dialysis tubing (SnakeSkin^TM^ Dialysis Tubing, 10K MWCO, 35 mm dry I.D., 35 feet, Thermo Scientific, #88245), pre-soaked in distilled water, and dialyzed against distilled water for 5 days at 40°C with continuous stirring. The dialysis medium was replaced twice daily to remove unreacted methacrylic anhydride, methacrylic acid, and residual salts. After dialysis, the purified GelMA solution was diluted 1:1 with distilled water, heated to 60°C for 15 min under light-protected conditions, and filtered under vacuum using 0.22 µm membrane filters to remove particulate debris. The filtered solution was aliquoted into sterile tubes, frozen at −80°C for at least 48 h and subsequently lyophilized for 5 days to obtain dry GelMA. The lyophilized GelMA was stored at −20°C until further use. The degree of methacrylation (DoM) of the GelMA batch used in this study was quantified using proton nuclear magnetic resonance (^1^H-NMR) spectroscopy, based on the reduction in the integrated intensity of the lysine methylene proton peak relative to that of unmodified gelatin (**Figure S1**).

### 2.2 Fabrication of photomasks for stiffness generation

Photomasks measuring 10.5 × 10.5 mm^2^ were designed to modulate light exposure during hydrogel fabrication. The masks incorporated discrete transparency levels (10%, 55%, and 100%) and a continuous transparency gradient ranging from 5% to 100%, enabling spatial control of light exposure during GelMA photopolymerization. All designs were created using Microsoft PowerPoint and exported as Portable Document Format (PDF) files to preserve layout fidelity. The finalized photomasks were printed onto transparent polymer films (0.1 mm thick; OHP; #SQ-6633) using a bizhub c651i printer (Konica Minolta) at 600 dots per inch (dpi). These photomasks were subsequently used to control the intensity and spatial distribution of light during photopolymerization, enabling the generation of GelMA hydrogels with spatially defined, tunable stiffness profiles within microfluidic devices.

### 2.3 Fabrication of GelMA hydrogels within microfluidic devices

A 10% (w/v) GelMA precursor solution was prepared by dissolving lyophilized GelMA in PBS and incubating the solution at 37°C for ∼30 min to ensure complete dissolution. Visible-light-mediated photopolymerization was achieved using Tris(2,2-bipyridyl)ruthenium(II) chloride hexahydrate (‘Ruthenium: Ru’; Sigma-Aldrich, #224758) and sodium persulfate (SPS; Sigma-Aldrich, #216232) photoinitiators. This system enables the formation of hydrogels with tunable mechanical properties. Upon exposure to visible light (JOBMATE, #JMWL30WP, 30W, 400-450 nm), Ru^2+^ undergoes photoexcitation and is oxidized to Ru^3+^ via electron transfer to SPS, generating reactive sulfate radical species that initiate free-radical polymerization of the methacryloyl groups on the GelMA chains, thereby forming a covalent network. [48] To prepare the hydrogel precursor, Ru and SPS were separately dissolved in PBS and added to the GelMA solution to achieve final concentrations of 0.5 mM Ru and 5 mM SPS. The mixture was vortexed thoroughly to ensure homogeneous distribution of the photoinitiator components.

GelMA hydrogels were fabricated within commercially available 3D cell culture microfluidic devices (idenTx 3 chips, AIM Biotech Pte. Ltd.), which have been widely used for 3D culture and cancer invasion studies. [49–52] Each device consists of a plastic-based chip (75 mm × 25 mm) incorporating three independent microfluidic channels. Each device contains a central gel channel (1.3 mm wide, 10.5 mm long, and 0.25 mm high) flanked by two adjacent media channels, each 0.5 mm in width. To control spatial crosslinking of the hydrogel, photomasks were affixed to the bottom optically clear laminate of the microfluidic devices before gel loading. Approximately 15 µL of the GelMA precursor solution was carefully introduced into the central gel channel through both inlets until the advancing gel fronts met in the middle of the gel region. The hydrogel was then polymerized under visible light at 30 mW/cm^2^ for 3 min. The use of photomasks enabled the generation of hydrogels with either discrete stiffness profiles or defined linear stiffness gradients within the gel channel. Following photopolymerization, the devices were mounted into AIM plate holders (AIM Biotech Pte. Ltd.) and hydrated by sequentially introducing PBS into the media channels (70 µL into one port and 50 µL into the opposing port of the same channel). This procedure was repeated for the second media channel to ensure complete hydration. Additional PBS was added to the peripheral reservoir of the AIM holder to prevent evaporation. The assembled devices were stored at 4°C overnight and used the following day for mechanical characterization by nanoindentation or for subsequent cell-seeding experiments.

### 2.4 Nanoindentation

The Young’s modulus of the fabricated GelMA hydrogel systems was measured with the Optics11 Life Chiaro Nanoindenter using a spherical probe (*k* = 0.028 N/m; tip radius = 25 µm) to characterize the spatial stiffness distribution along the gel channel. Before mechanical testing, the laminate layer sealing the underside of the microfluidic devices was removed to expose the polymerized hydrogels for direct indentation assessment. To minimize adhesive interactions between the indenter probe and the hydrogel surface, the probe was pre-coated with a 1% (w/v) Pluronic F-127 solution (Sigma-Aldrich, #P2443-250G). Mechanical measurements were performed with the samples immersed in 1x PBS at room temperature using the indentation control mode. A 1 × 18 matrix scan sampled an 8.5 mm region along the longitudinal axis of each hydrogel channel, with a 500 µm step size between consecutive indentation points. Each indentation was performed to a maximum depth of 2 µm using an approach/retraction speed of 2 µm/s. The apparent Young’s modulus at each indentation site was calculated using the Hertzian contact model, assuming a Poisson’s ratio of 0.5. Data acquisition and modulus calculations were performed using Optics11 DataViewer software (v.2.7.0). The Hertzian model was fitted over the full indentation range from the identified contact point to the maximum indentation depth of 2 µm. Individual load-indentation curves were included in the analysis when a clear probe-sample contact point was identified at zero indentation, and the loading response was adequately described by the Hertzian model (*R*^2^ ≥ 0.9). Curves exhibiting excessive noise, discontinuities, or abnormal adhesion were excluded from the analysis.

### 2.5 Scanning Electron Microscopy (SEM)

SEM was used to compare the dried microarchitecture of regions corresponding to different positions along the gradient. Hydrogel samples were thoroughly washed in MilliQ water to remove residual salts and unreacted components, flash-frozen in liquid nitrogen, and lyophilized for 12 h. The resulting dried samples were mounted in a cryo-ion milling system (LEICA EM TIC 3X), cooled to −150 °C, and milled at an operation voltage of 8 kV and a 3-mA current to expose a clean internal cross-sectional surface for imaging. The samples were subsequently sputter-coated (Leica EM ACE200) with a 1 nm carbon layer to enhance surface conductivity. SEM images were acquired using a ZEISS GeminiSEM 560 field-emission scanning electron microscope (FE-SEM) operated at an accelerating voltage of 1 kV.

### 2.6 Cell culture

Four human cancer cell lines were used in this study: two breast cancer cell lines, MDA-MB-231 (ATCC, #HTB-26^TM^) and MCF-7 (ATCC), both obtained from the lab of Chwee Teck Lim at MBI; a tongue squamous cell carcinoma cell line, CAL-27 (ATCC, #CRL-2095^TM^), kindly provided by the lab of Andrew Holle at MBI; and a colorectal carcinoma cell line, HCT116 (ATCC, #CCL-247^TM^). Additionally, NES-GFP-expressing MDA-MB-231 cells were provided by the lab of Andrew Holle at MBI and used for live imaging. MDA-MB-231, MCF-7, CAL-27 and NES-GFP MDA-MB-231 cells were cultured in Dulbecco’s Modified Eagle medium (DMEM; Gibco, #10569010), while HCT116 cells were maintained in McCoy’s 5A medium (Gibco, #16600082). All culture media were supplemented with 10% (v/v) fetal bovine serum (FBS; Gibco, #A5670701) and 1% (v/v) Penicillin-Streptomycin solution (Gibco, #15140122) to support cell growth and prevent microbial contamination. Cells were maintained in a humidified incubator at 37°C with 5% CO_2_ under standard culture conditions. Culture media were refreshed every 2-3 days to ensure adequate nutrient supply and pH stability. Cells were passaged upon reaching approximately 80% confluence using standard trypsinization procedures to maintain exponential growth and cellular viability for downstream experiments.

### 2.7 Cell seeding and culture in microfluidic devices

Before cell seeding, microfluidic devices containing stiffness gradient hydrogels were sterilized under UV light in a biosafety cabinet for 30 minutes, followed by three sequential washes with PBS to reduce the risk of contamination introduced during hydrogel formation. Growth medium was then introduced into both media channels, and the devices were pre-equilibrated in a humidified incubator at 37°C with 5% CO_2_ for 1 h to establish stable culture conditions. Human cancer cell lines (MDA-MB-231, MCF-7, CAL-27, and HCT116) were prepared for seeding by washing with PBS and detaching with 0.05% trypsin-EDTA for 3 min at 37°C. Detached cells were collected in fresh growth medium and centrifuged at 242 × g for 3 min. After removal of the supernatant, the resulting cell pellet was resuspended in 1 mL of complete growth medium to obtain a uniform cell suspension. Following culture media equilibration, 20 µL of growth medium was added to the designated media channel port, after which 20 µL of cell suspension containing approximately 1 × 10^5^ cells (5 × 10^6^ cells/mL) were introduced into the inlet of the same port. The devices were left undisturbed for 3 min to allow uniform cell distribution within the media channel, which was confirmed by microscopic inspection.

To promote cell attachment at the hydrogel-media channel interface, the plate holders containing the mounted microfluidic devices were gently tilted to approximately 90° relative to the hydrogel stiffness gradient axis. The devices were maintained in this orientation overnight at 37°C with 5% CO_2_, enabling cells to settle along the hydrogel boundary and between the device pillars containing the hydrogel, to set a uniform starting point for cell invasion. The following day, the devices were returned to a flat orientation in the incubator. Culture medium was replenished daily throughout the experiment. Cells were maintained for up to 5 days for MDA-MB-231 and MCF-7 cells, and for up to 8 days for CAL-27 and HCT116 cells, reflecting differences in invasion kinetics across cell lines. Highly invasive MDA-MB-231 cells reached quantifiable invasion distances within 5 days, whereas the slower-invading CAL-27 and HCT116 cells required longer culture periods to achieve measurable invasion within the hydrogel constructs. MCF-7 cells remained largely confined to the cell-gel interface with minimal invasion after 5 days of culture. Live-cell imaging was performed on day 5 using stably transduced MDA-MB-231 cells expressing nuclear export signal-tagged green fluorescent protein (NES-GFP) to visualize and assess cell invasion dynamics within the hydrogel microenvironment. As previously described, [53] the fluorescently labelled cell line was generated through lentiviral transduction using the Lenti-X^TM^ packaging system (Takara Bio) in the presence of 5 µg/mL polybrene (Sigma-Aldrich). A pCDH lentiviral construct encoding NES-GFP was used to introduce cytoplasmic GFP expression into MDA-MB-231 cells. Successfully transduced cells were isolated by fluorescence-activated cell sorting using a Sony SH800S cell sorter.

### 2.8 EdU incorporation assay

Cell proliferation within stiffness gradient hydrogels was evaluated using the Click-iT^TM^ Plus EdU cell proliferation kit with Alexa Fluor^TM^ 647 (Thermo Fisher Scientific; #C10640), which detects proliferating cells by incorporating the thymidine analogue 5-ethynyl-2’-deoxyuridine (EdU) into newly synthesized DNA during S phase. On day 5 of culture, a 20 µM EdU working solution was prepared by diluting 10 µL of a 10 mM EdU stock solution into 5 mL of fresh growth medium. The EdU-supplemented medium was used to replace the existing culture medium within the microfluidic devices, and cells were incubated for 6 h under standard culture conditions (37°C, 5 % CO_2_) to allow EdU incorporation. Following labeling, samples were fixed overnight at 4°C in 3.7% (w/v) formaldehyde solution (Sigma-Aldrich; #252549). The devices were subsequently washed three times with PBS containing 2% (w/v) bovine serum albumin (BSA; Sigma-Aldrich; #A941850G) to remove residual fixatives. Cell membranes were permeabilized by incubation with 0.1% (w/v) Triton X-100 (Sigma-Aldrich) for 1 h at room temperature to facilitate access of detection reagents to intracellular DNA. After additional washes with 2% BSA in PBS, the samples were incubated for 1 h at room temperature with the Click-iT^®^ Plus reaction cocktail, comprising 1 × Click-iT^®^ reaction buffer, copper protectant, Alexa Fluor^®^ picolyl azide, and 1 × Click-iT^®^ EdU buffer additive. This copper-catalyzed azide-alkyne cycloaddition reaction enabled the selective fluorescent labelling of incorporated EdU. Following the reaction, samples were washed with 2% BSA in PBS and counterstained with Hoechst^®^ 33342 (Invitrogen; #H3570) for 1 hour at room temperature to visualize the cell nuclei. Subsequent confocal imaging and quantification of Hoechst-positive and EdU-positive nuclei were performed as described in the imaging and image analysis section.

### 2.9 Matrix metalloproteinase inhibition assay

To evaluate the role of matrix metalloproteinase (MMP) activity in the invasion of MDA-MB-231 breast cancer cells within stiffness gradient hydrogels, an MMP inhibition assay was performed using the broad-spectrum hydroxamate-based inhibitor GM6001 (Merck; #CC1010), dissolved in dimethyl sulfoxide (DMSO). Stiffness gradient hydrogels were fabricated in microfluidic devices as previously described. Before cell seeding, the hydrogels were pre-incubated with a growth medium containing 25 µM GM6001 for 30 min at 37°C to allow uniform diffusion of the inhibitor throughout the hydrogel matrix. The GM6001 concentration was selected based on previous studies demonstrating effective inhibition of MMP-dependent invasion and matrix degradation in MDA-MB-231 cells at 25 µM. [54–57] Following pre-treatment, MDA-MB-231 cells were seeded into the media channels as described above. The culture medium was supplemented with 25 µM GM6001 throughout the experiment to ensure continuous MMP inhibition. The medium containing the inhibitor was refreshed daily during the five-day culture period. Control devices were processed in parallel using inhibitor-free medium under the same conditions. At the end of the five-day invasion assay, the microfluidic devices were fixed using formaldehyde solution as described above, stained with Hoechst^®^ 33342 (Invitrogen; #H3570) to visualize cell nuclei. Subsequent confocal imaging and quantification of cell invasion across the stiffness gradient were performed as described in the imaging and image analysis section.

### 2.10 Immunofluorescence

Immunofluorescence staining was performed after the specified culture periods to assess invasion, cellular morphology, and protein localization within stiffness gradient hydrogel systems. MDA-MB-231 and MCF-7 breast cancer cells were analyzed after 5 days of culture, while CAL-27 tongue carcinoma and HCT116 colorectal cancer cells were analyzed after 8 days, reflecting differences in invasion kinetics. At the end of the culture period, devices were washed four times with PBS. Samples were fixed overnight at 4°C using 3.7% (w/v) formaldehyde solution (Sigma-Aldrich; #252549) to preserve cellular architecture and protein integrity. Following fixation, devices were washed four times with PBS to remove excess fixative and minimize background fluorescence. Fixed samples were permeabilized with 0.1% (v/v) Triton X-100 (Sigma-Aldrich) for 1 h at room temperature to enable antibody access to intracellular targets. Non-specific antibody binding was reduced by blocking samples for 2 h at room temperature in PBS containing 2% (w/v) BSA (Sigma-Aldrich; #A941850G) under gentle agitation. After blocking, samples were incubated with primary antibodies diluted 1:100 in 2% BSA at 4°C for 48 h to facilitate diffusion of the antibodies throughout the hydrogel. Primary antibodies used included YAP (Cell Signaling Technology, #14074, rabbit), Lamin A/C (Abcam, #ab238303, mouse), PDHA1 (Abcam, #ab110330, mouse), and MECR (Abcam, #ab254707, rabbit), selected based on their relevance to mechanotransduction, nuclear architecture, and metabolic regulation. Following primary antibody incubation, samples were washed four times with PBS to remove unbound antibodies. Secondary antibody staining was performed by incubating samples overnight at 4°C with fluorophore-conjugated secondary antibodies diluted 1:200 in 2% BSA, including CF^®^ 568 goat anti-mouse (Biotium; #20301) and CF^®^ 640R goat anti-rabbit antibodies (Biotium; #20176). To visualize filamentous actin, CF^®^ 488A Phalloidin (Biotium; #00042) was included during secondary antibody incubation. After PBS washing, nuclei were counterstained with Hoechst 33342 (Invitrogen; #H3570) for 1 h at room temperature. Final PBS washes were carried out to remove excess nuclear dye, and stained samples were stored in PBS before imaging.

### 2.11 Imaging and image analysis

All endpoint fluorescence imaging experiments to assess cell invasion, proliferation, cellular morphology, cytoskeletal organization, and protein localization within discrete-stiffness and stiffness gradient hydrogel systems were performed using a BC43 benchtop spinning-disk confocal system (Andor). To ensure quantitative comparison across experimental conditions, identical imaging parameters, including laser power and exposure time, were maintained for samples within each assay. For EdU incorporation assay, MMP inhibition assay, and immunofluorescence studies of YAP and Lamin A/C, z-stack images were acquired using a 20×/0.8 NA objective, with a lateral pixel size of 0.31 × 0.31 µm^2^ and a z-step size of 3 µm. The BC43 montage function was used to capture the entire length of the microfluidic devices, enabling visualization and quantification of cell invasion, proliferation, cell morphology and protein expression across the stiffness gradient. For PDHA1 and MECR immunofluorescence studies, higher-magnification z-stack images were acquired using a 40×/0.75 NA objective, with a lateral pixel size of 0.15 × 0.15 µm^2^ and a z-step size of 3 µm, to examine their spatial distribution and intracellular localization across the stiffness gradient hydrogels.

Confocal images acquired from the EdU incorporation and MMP inhibition assays were segmented using the cell module in Imaris software (v10.1.1; Oxford instruments Andor) to identify and quantify cell nuclei. Images were smoothed using a filter width of 0.231 µm, followed by background subtraction with a sphere diameter of 20 µm. Nuclei were detected using intensity-based thresholding and filtering to distinguish individual nuclei from background signals. The spatial coordinates of the detected nuclei were subsequently exported to Excel files for further quantitative analysis. For the EdU incorporation assay, the Hoechst and EdU fluorescence channels were used to quantify the total number of Hoechst-positive and EdU-positive nuclei. The EdU-positive fraction was calculated within consecutive 1.05 mm bins along the stiffness gradient as the number of EdU-positive nuclei divided by the total number of nuclei in each bin. For the MMP-inhibition assay, the spatial coordinates of Hoechst-positive nuclei were used to identify cells that had invaded from the seeding channel into the hydrogel region. Cell counts were determined for each stiffness region and invasion distance category to compare invasion patterns between control and GM6001-treated conditions.

For 3D image analysis of raw confocal datasets from stiffness gradient hydrogels, the datasets were subdivided into ten equally spaced regions of 1,050 µm along the gradient axis to enable region-specific assessment of mechanical effects on cell behavior. Prior to segmentation, background fluorescence was subtracted using Fiji software [58] to reduce background signal and improve the identification of cellular structures. Automated cell segmentation was performed using Cellpose version 4.0.6 with the Cellpose-SAM model. [59] Whole-cell masks were generated using three fluorescence channels: F-actin (phalloidin), Hoechst (nuclei), and either YAP or PDHA1, depending on the experimental group. The outline of the segmented cells was compared to the F-actin (Phalloidin) channel for quality control, while nuclear masks were generated independently from the Hoechst channel. An input diameter of 120 pixels, 2000 dynamics iterations, and a stitch threshold of 0.5 were applied. Nuclear segmentation was performed separately using the same model, with anisotropy set to 9 and 3D segmentation enabled. Segmentation outputs were refined in Fiji using a custom macro developed to improve spatial accuracy. Nuclear masks were intersected with their corresponding cell masks, and nuclear labels were reassigned to match their parent cell labels to maintain consistent object identity. Cytoplasmic regions were generated by subtracting nuclear masks from total cell masks, enabling independent quantification of nuclear and cytoplasmic compartments. Final 3D morphometric measurements, including cell and nuclear volumes, and their corresponding protein fluorescence intensities, were extracted using the MorphoLibJ plugin (version 1.6.4) in Fiji, [60] providing a robust quantitative assessment of morphological changes across regions of varying hydrogel stiffness.

For live-cell imaging, time-lapse imaging was performed using a Zeiss Celldiscoverer 7 microscope to monitor cancer cell invasion dynamics within stiffness gradient hydrogels. GFP-tagged MDA-MB-231 breast cancer cells were imaged over a 24 h period on day 5 of culture, with images acquired at 10-min intervals. Throughout imaging, the microscope’s environment control system was maintained at 37°C with 5% CO_2_. Image sequences were analyzed using Imaris (Oxford Instruments). Cells were segmented using the surface module. Surface smoothing was applied using a surface-detail parameter of 1.82 µm, and background subtraction was performed using a largest-sphere diameter of 40 µm. Cell trajectories were reconstructed using the autoregressive motion-tracking algorithm, with a maximum linking distance of 34 µm and a maximum gap size of five frames. Tracking accuracy was visually inspected, and incorrectly segmented or linked objects were manually corrected or excluded where necessary. Quantitative migration parameters, including track length, net displacement, mean migration speed and track straightness, were exported from the Imaris Statistics module for subsequent quantitative analysis. To assess migration directionality, cell trajectories were analyzed using a custom Python script. The stiffness gradient was divided into ten consecutive 1,050 µm regions, with cells assigned according to their initial X-coordinates. Net displacement was calculated as the Euclidean distance between initial and final positions, while migration direction was determined using the two-argument arctangent function, with 0° representing downward migration and angles increasing clockwise. Migration directions were grouped into 12 angular sectors (30° each) and visualized as rose plots, where radial length represented the percentage of cells migrating in each direction and sector color indicated their mean net displacement. Consistent angular intervals, radial scales, and displacement color scales were maintained across all regions for comparison.

### 2.12 Low-input bulk RNA sequencing and analysis

Uniform soft (∼3 kPa), intermediate (∼8 kPa), and stiff (∼15 kPa) GelMA hydrogels were fabricated via photopolymerization within microfluidic devices. MDA-MB-231 cells were cultured within the devices for five days as described above. Four biological replicates were prepared for each stiffness condition (*N* = 4), with each biological replicate comprising hydrogels pooled from three devices to obtain sufficient material for RNA extraction. To selectively recover cells that had invaded the hydrogel while excluding cells remaining in the seeding channel, the bottom laminate of each microfluidic device was carefully peeled off to expose the hydrogel. The hydrogel within the hydrogel channel, containing the invaded cells, was then carefully scraped out and transferred into 200 µL of TRIzol reagent (Ambion; #15596026) to initiate cell lysis, while the cells remaining in the seeding channel were left undisturbed and were not collected or lysed. Samples were homogenized by repeated pipetting through a 27-gauge needle attached to a 1 mL syringe, followed by vortexing to ensure complete disruption. Homogenized lysates were stored at −80°C until RNA extraction. All reagents used during RNA isolation were certified DNase-, RNase-, and protease-free and, where applicable, prepared using HyPureTM Molecular Biology Grade Water (Cytiva). Work surfaces and equipment were decontaminated with RNaseZap^TM^ (Invitrogen) to minimize RNA degradation.

Total RNA was extracted using the chloroform-isopropanol method according to the manufacturer’s protocol. Briefly, frozen lysates were thawed and thoroughly mixed with chloroform at room temperature, then centrifuged at 14,000 × g for 20 min at 4°C. The aqueous (RNA-containing) phase was transferred to fresh tubes, and RNA was precipitated using cold isopropanol and pelleted by centrifugation under identical conditions. RNA pellets were washed twice with 75% ethanol, centrifuged, air-dried for 5 min, and resuspended in HyPure^TM^ water before storage at −80 °C. RNA quality and integrity were assessed using the TapeStation High Sensitivity RNA ScreenTape Analysis assay. Only samples with RNA integrity number equivalent (RINe) values greater than 8.0 were selected for downstream processing. For cDNA synthesis and library preparation, 2 ng of total RNA per sample was processed using the NEBNext^®^ Single Cell/Low Input RNA Library Prep Kit for Illumina^®^, following the manufacturer’s instructions. Libraries were indexed with NEBNext Multiplex Oligos and amplified with 9 PCR cycles. The non-stranded libraries were sequenced by NovogeneAIT Genomics (Singapore) on the Illumina NovaSeq X platform using paired-end 150 bp (PE150) sequencing, with a target sequencing depth of 20 million reads per sample. Post-alignment quality-control analysis reported an average of 25.13 million reads per sample.

Raw RNA-sequencing reads were subjected to quality control and preprocessed with fastp (v0.19.5; PMID: 30423086), [61] then aligned to the human reference genome (GRCh38) with the STAR aligner (v2.7.8a). [62] The mean alignment rate was 91.19%, with a mean uniquely paired alignment rate of 84.77%. Gene-level counts were generated with HTSeq (v0.11.0) [63] based on Ensembl transcript annotations (release 105). All computational analyses were performed within the Partek Flow cloud platform (Build 12.5.0) with default parameters. Prior to differential gene expression analysis, lowly expressed genes were filtered out by retaining only genes with at least 10 reads in at least four samples. Differential gene expression analysis was conducted using the DESeq2 package (v1.40.2 in Bioconductor 3.17), [64] with hydrogel stiffness condition included as the sole explanatory variable in the statistical model. No additional covariates were included. Pairwise comparisons were performed between stiff and soft, intermediate and soft, and stiff and intermediate hydrogel conditions. Genes with an adjusted *p-*value < 0.1 and an absolute log2 fold change ≥ 0.5 were considered differentially expressed. Gene set enrichment analysis (GSEA) was performed using WebGestalt (WEB-based GEne SeT AnaLysis Toolkit; 2024) [65, 66] for *Homo sapiens*, using Kyoto Encyclopedia of Genes and Genomes (KEGG) pathway gene sets. Genes were ranked according to DESeq2 Wald statistic, and enrichment significance was assessed using 1000 permutations, with gene set sizes restricted to a minimum of 5 and a maximum of 2000 genes. Pathways with an adjusted *p-*value < 0.05 were considered significantly enriched. Data visualization and graphical outputs were generated using OriginPro 2026 and TBtools (v2.136). [67]

### 2.13 Statistical analysis

All statistical analyses were performed using GraphPad Prism 11 (GraphPad Software, Inc.). Data visualization was performed using OriginPro 2026 and GraphPad Prism version 11.0.2.

Before hypothesis testing, data distributions were assessed for normality using the Shapiro-Wilk test, and homogeneity of variance was assessed using Levene’s test. Comparisons among multiple groups were performed using one-way analysis of variance (ANOVA), followed by Tukey’s post hoc multiple comparisons test for pairwise comparisons, unless otherwise specified. Quantitative data are presented as the mean ± standard deviation (SD) or mean ± 95% confidence intervals (CI), as specified in the corresponding figure captions. Throughout the manuscript, *N* denotes the number of independent experimental replicates (such as, independent hydrogel or cell culture experiment), whereas *n* denotes the number of individual measurements within those experiments (e.g., cells, or cell tracks). Both *N* and *n* are reported in the corresponding figure captions for each dataset. Unless otherwise stated, experiments were performed using at least three independent experimental replicates (*N* ≥ *3*). Statistical significance was defined as *p* < 0.05. Data presented in the single-cell distribution plots were normalized to the corresponding values in the softest region and subsequently log_2_-transformed for plotting.

## 3 Results

### 3.1 Fabrication and characterization of a microfluidic GelMA stiffness gradient platform

To generate a mechanically heterogeneous 3D cancer cell invasion model, GelMA was photopolymerized within a commercially available three-channel microfluidic chip (idenTx 3 chip, AIM Biotech Pte. Ltd.) using a gradient photomask and ruthenium-sodium persulfate (Ru/SPS) visible light photoinitiators (**Figure 1A**). The stiffness gradient was oriented along the longitudinal axis of the central hydrogel channel (Channel 2), allowing cells seeded at the adjacent channel interface (Channel 1) to invade orthogonally into regions with different local material properties, while the remaining channel was filled with cell culture medium (Channel 3) (**Figure 1A, B**). This configuration enabled multiple mechanical regimes to be evaluated within a single construct.

**Figure 1.**
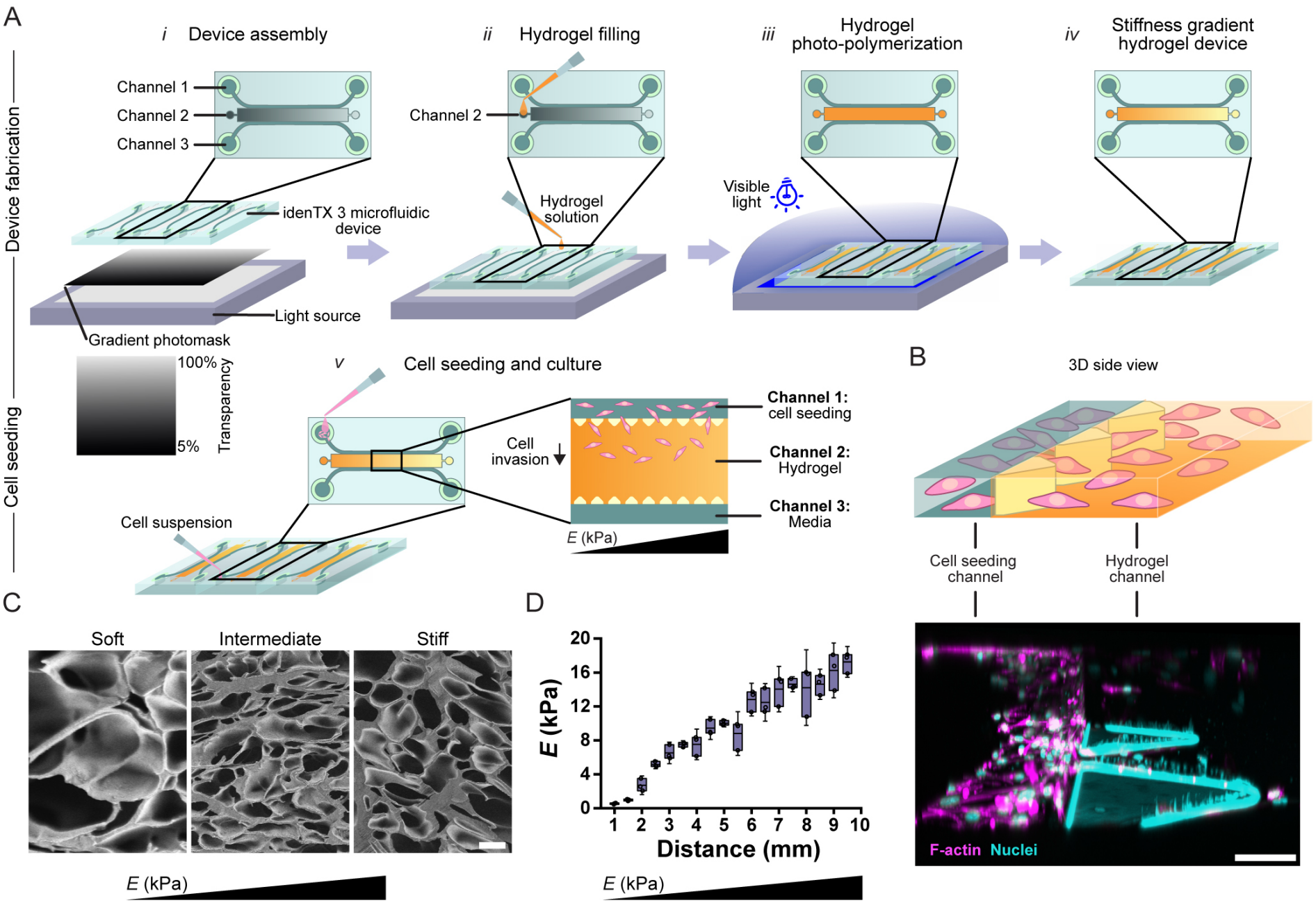
Fabrication and validation of a microfluidic GelMA stiffness gradient platform. (A) Schematic illustrating device fabrication and spatial control of hydrogel stiffness gradient: (i) a transparency gradient photomask (5-100%) was aligned beneath the microfluidic device and on top of a visible-light source; (ii) GelMA hydrogel solution mixed with visible-light sensitive photoinitiator system, Ruthenium and sodium persulfate was introduced into the middle channel (channel 2) of the microfluidic device; (iii) and exposed to visible light to spatially modulate GelMA polymerization leading to (iv) formation of continuous GelMA stiffness gradients along the hydrogel channel. (v) Cells are introduced via the seeding channel (channel 1) and localize at the interface of the hydrogel channel (channel 2) prior to invasion. (B) Schematic (top) and representative immunofluorescence image (bottom) of the microfluidic device showing cancer cells seeded in the cell-seeding channel invading into the hydrogel channel via triangular micropillar barriers (F-actin, magenta; nuclei, cyan). (C) Representative scanning electron microscopy images acquired from regions corresponding to soft, intermediate, and stiff regions along the stiffness gradient. (D) Quantification of Young’s modulus, *E*, at different positions along the stiffness gradient hydrogel. Box-and-whisker plots show the distribution of indentation measurements at each position. The central line represents the mean, while the lower and upper boundaries of the box correspond to the 25th and 75th percentile, respectively, and the whiskers extend to the mean ± 1.5 SD. Individual data points represent indentation measurements obtained from *N* = 3 independently fabricated hydrogels. Scale bar: 50 µm (B) and 20 µm (C).

Scanning electron microscopy (SEM) from soft, intermediate, and stiff regions of the gradient showed qualitative differences in dried microarchitecture, with apparently larger voids toward the softer end of the gradient, as has been previously reported (**Figure 1C**). [35] Nanoindentation at 18 positions spaced 500 µm apart sampled 8.5 mm of the hydrogel channel and revealed an approximately linear increase in Young’s modulus, *E*, from ∼0.5 to 18 kPa (gradient strength: ∼2 kPa/mm) (**Figure 1D**), spanning values reported for healthy, fibrotic, and malignant breast tissue. [8] Together, these results establish a continuous GelMA gradient platform within a microfluidic device in which increasing modulus is accompanied by changes in matrix architecture. These devices can therefore be used for spatially resolving cancer cell invasion across a tumor-associated modulus range.

### 3.2 MDA-MB-231 cells invade farther in stiffer regions of the gradient

To investigate cancer cell invasion into the GelMA stiffness gradient platform, MDA-MB-231 metastatic breast cancer cells were seeded along the hydrogel interface and observed for 5 days of culture (**Figure 1A**). By day 5, MDA-MB-231 cells had migrated between the micropillars and invaded into the adjacent GelMA hydrogel channel (**Figure 1B**; **Figure 2A**). Enlarged views of soft, intermediate, and stiff regions revealed marked spatial variation in invasion depth, with the deepest invasion observed in stiffer regions (**Figure 2B**). 3D segmentation of F-actin and nuclei enabled individual cell positions and morphologies to be quantified throughout the hydrogel (**Figure 2C, D**).

**Figure 2.**
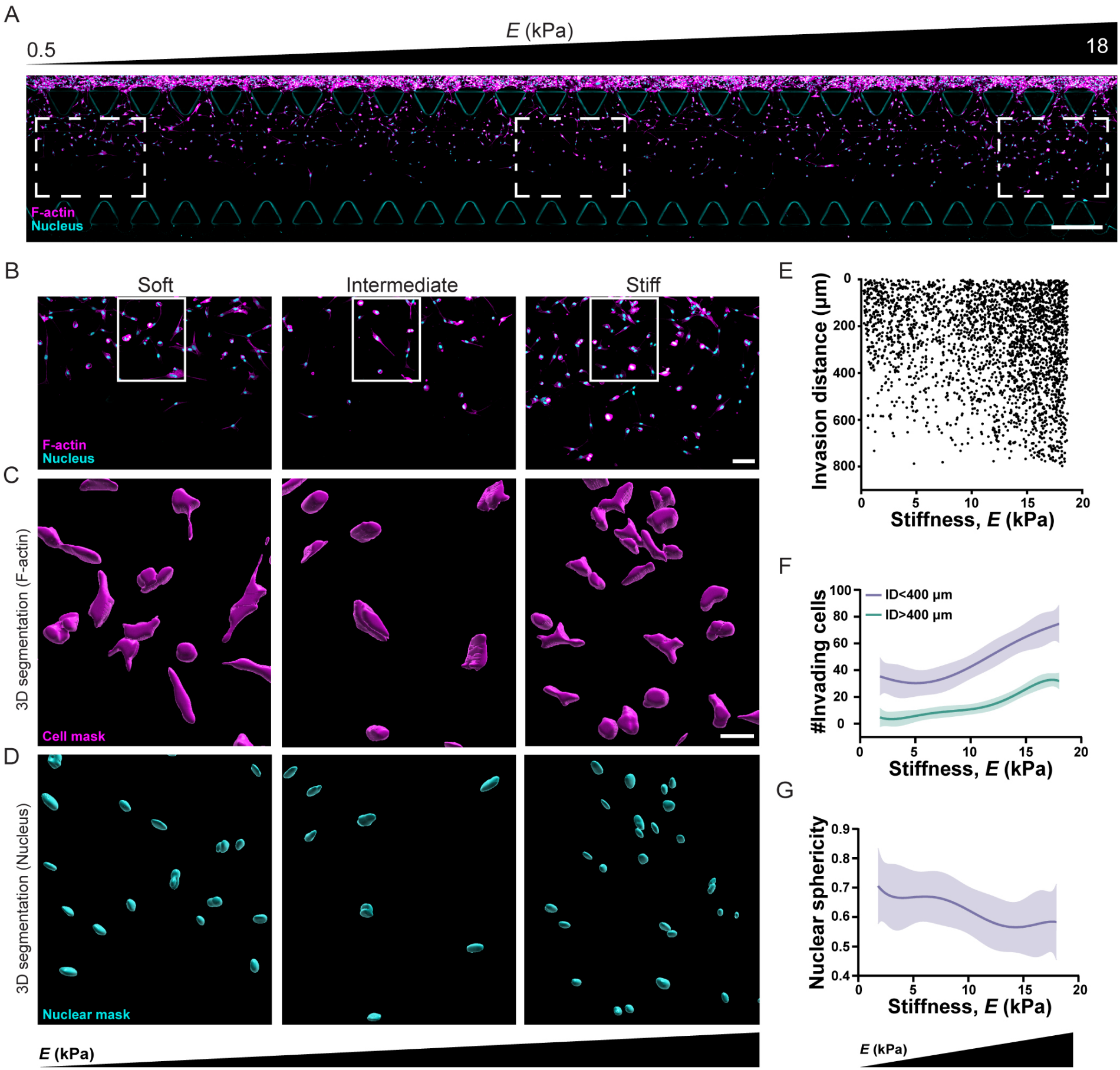
Spatial distribution and morphology of MDA-MB-231 cells across a 3D GelMA stiffness gradient hydrogel. (A) Representative immunofluorescence images showing MDA-MB-231 cell invasion from the seeding channel into the GelMA hydrogel along the stiffness gradient (F-actin, magenta; nuclei, cyan). Dashed boxes indicate representative regions selected from soft, intermediate, and stiff regions of the gradient for higher-magnification visualization. (B) Higher-magnification images of the corresponding soft, intermediate, and stiff regions indicated in (A), showing F-actin (magenta) and nuclei (cyan) of invading cells. (C, D) Representative 3D segmentation of cells from the corresponding soft, intermediate, and stiff regions, showing (C) whole-cell masks (magenta) and (D) nuclear masks (cyan) used for quantitative 3D morphometric analysis. (E) Spatial distribution of invading cells across the GelMA stiffness gradient, with each point representing an individual segmented cell. (F, G) Quantification of (F) number of invading cells within invasion distance (ID) > or < 400 μm, and (G) nuclear sphericity across stiffness gradient. Individual data points represent single-cell measurements (E). Data are presented as the mean ± 95% CI. *N* = 7; *n* = 4342 (E, F) and *N* = 3; *n* = 2089 (G). Scale bars: 500 µm (A), 100 µm (B) and 20 µm (C and D).

Spatial mapping of individual cell positions revealed a greater invasion depth distribution in stiffer regions of the gradient, with the most deeply invading cells occurring predominantly above ≈10 kPa (**Figure 2E**). To further characterize stiffness-dependent invasion, cells were categorized according to their distance from the cell-gel interface (<400 µm and >400 µm). The number of cells in both regions increased toward the stiff end of the gradient (**Figure 2F; Figure S2A, D).** Notably, many cells were found close to the interface across all stiffnesses, indicating that the cell distribution reflects an expansion of the deeply invasive population rather than a uniform shift in all cells (**Figure 2A**). To further assess the influence of matrix stiffness on cell invasion, MDA-MB-231 cells were cultured in discrete-stiffness GelMA hydrogels, with more cells invading intermediate and stiff hydrogels than soft hydrogels (**Figure S3A-C)**. Spatial mapping revealed that cells invaded across a broad range of depths under each discrete-stiffness condition (**Figure S3D-F**), suggesting that the distinct spatial invasion patterns observed in the gradient hydrogels were associated with variations in matrix stiffness.

Nuclear sphericity decreased with increasing stiffness, whereas cell volume, nuclear volume, and cell sphericity showed no consistent monotonic relationships with stiffness or invasion depth (**Figure 2G; Figure S2B, C, E, F; Figure S4**). Thus, greater invasion in stiffer regions was accompanied by altered nuclear shape rather than consistent changes in cell or nuclear size. Taken together, these findings reveal a non-linear association between local matrix properties and MDA-MB-231 invasion, with the greatest invasion depths observed in the stiffest regions of the device.

### 3.3 Cancer cell lines display distinct invasion profiles across the stiffness gradient

To determine whether the stiffness-associated invasion observed for MDA-MB-231 cells was conserved across different cancer cell lines, we examined MCF-7 breast cancer, HCT116 colorectal cancer, and CAL-27 tongue cancer cells in the gradient hydrogel platform. After 5 days, MCF-7 cells remained largely confined to the cell-gel interface, with minimal invasion across the stiffness gradient (**Figure S5A, B**). This behavior contrasted with that of the MDA-MB-231 cells at the same timepoint, demonstrating distinct invasion profiles between the two breast cancer cell lines.

After 8 days, HCT116 and CAL-27 cells invaded the hydrogel but displayed different spatial distributions across the gradient (**Figure S5A, B**). For HCT116 cells, the deepest invasion was concentrated within the stiffest regions of the hydrogel, while CAL-27 cells exhibited statistically significant but non-monotonic regional differences in invasion across the stiffness gradient (**Figure S5; Figure S6**). Because MCF-7 cells were analyzed after 5 days and HCT116 and CAL-27 cells after 8 days, these comparisons demonstrate qualitative differences in spatial invasion profiles but do not establish a quantitative ranking of invasiveness among cell lines. Together, these findings show that cancer cell lines exhibit distinct invasion profiles across the same mechanical landscape, ranging from minimal invasion to distinct stiffness-associated spatial distributions.

### 3.4 GM6001 treatment is associated with reduced MDA-MB-231 invasion across the stiffness gradient

To determine whether the increased invasion of MDA-MB-231 cells in stiffer regions reflected differential growth, EdU staining was carried out on day 5. The EdU-positive fraction did not vary detectably across the stiffness gradient, indicating that the day 5 spatial distribution of cells was not accompanied by a corresponding stiffness-dependent difference in S-phase entry (**Figure 3A, B, D, E**). Cancer cells can invade 3D matrices through protease-dependent and protease-independent mechanisms. [21, 68] To understand the contribution of proteolysis in the invasion of MDA-MB-231 cells, inhibition of matrix metalloproteinase (MMP) activity was carried out with the broad-spectrum inhibitor GM6001 throughout the 5 days of culture. GM6001 reduced the number of invading cells across the gradient (**Figure 3C, F; Figure S7**). The largest absolute difference occurred in the stiffest regions, where invasion of untreated cells was greatest (**Figure 3C, F; Figure S7**). Spatial mapping further revealed fewer cells reaching greater invasion depths following GM6001 treatment (**Figure S7C, D**), while cell numbers in the seeding channels remained relatively similar between conditions (**Figure S7A, B**). However, inhibition did not eliminate invasion, with invasion remaining greatest in the stiffer regions. These observations suggest a role for matrix proteolysis in MDA-MB-231 cell invasion, but they do not fully account for the association between local matrix stiffness and invasion.

**Figure 3.**
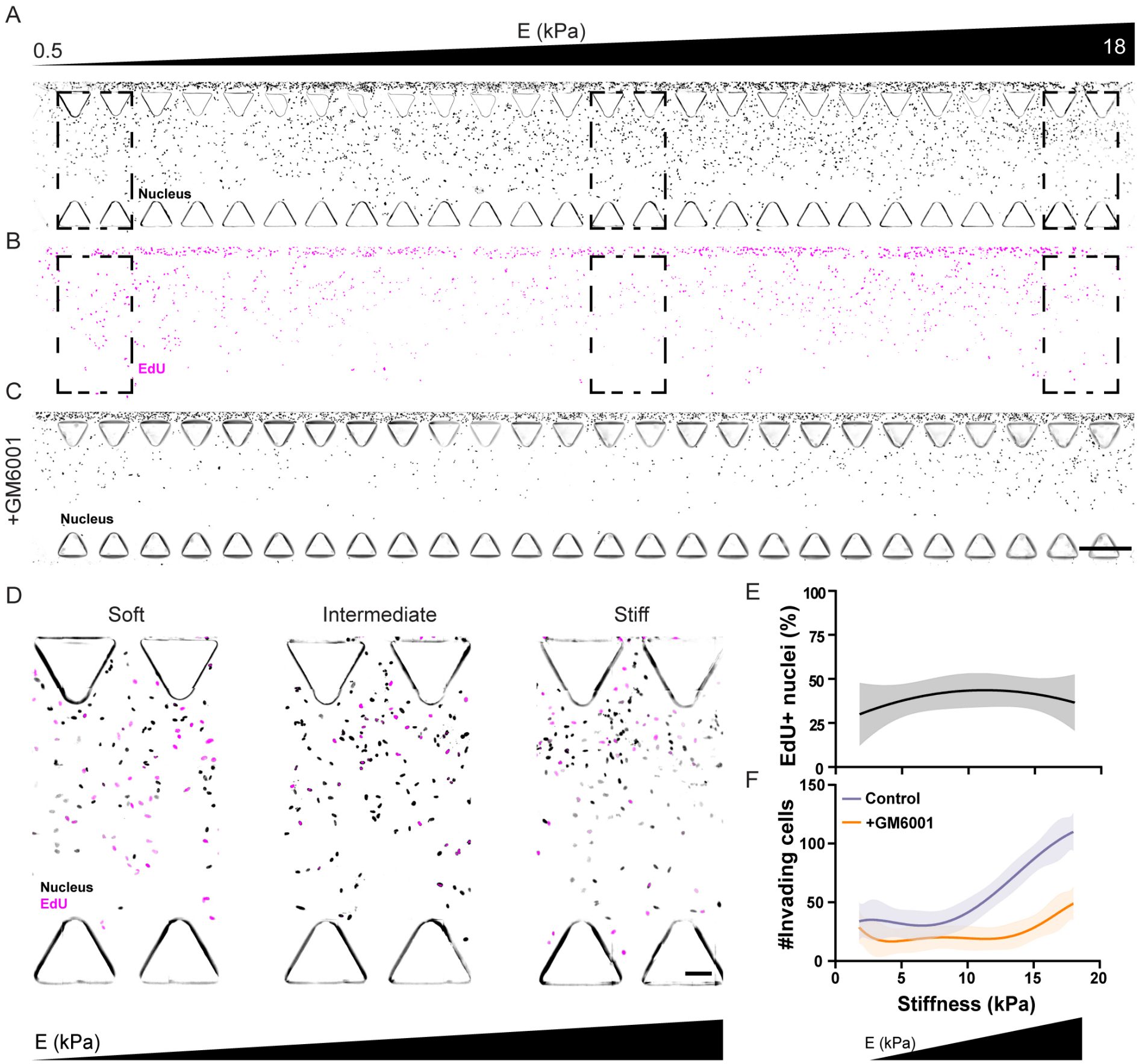
Matrix proteolysis but not proliferation is associated with invasion of MDA-MB-231 cells within 3D GelMA stiffness gradient hydrogels. (A, B) Representative immunofluorescence images showing the spatial distribution of (A) MDA-MB-231 cell nuclei and (B) EdU-positive nuclei across the GelMA stiffness gradient. Dashed boxes indicate representative soft, intermediate, and stiff regions selected for higher-magnification visualization. (C) Representative images showing the spatial distribution of MDA-MB-231 cell nuclei following treatment with the broad-spectrum MMP inhibitor GM6001 (+GM6001). (D) Higher-magnification images of the corresponding soft, intermediate, and stiff regions indicated in (A, B), showing nuclei (black) and EdU-positive cells (magenta). (E) Quantification of EdU-positive nuclei (%) across the stiffness gradient. (F) Quantification of cell invasion across the stiffness gradient under control and GM6001-treated conditions. Data are presented as the mean ± 95% CI. N = 3; *n* = 5678 (E) and N = 4; *n* = 2253 (F; controls) and 642 (F; +GM6001). Scale bar: 500 µm (A - C) and 100 µm (D).

### 3.5 MDA-MB-231 motility does not increase monotonically with stiffness

To determine how local matrix stiffness influences cell motility, MDA-MB-231 cells were tracked by live-cell imaging over 24 hours on day 5 of culture (**Figure 4A**). Migration directions were broadly distributed across all stiffness regions, without an obvious stiffness-dependent directional pattern (**Figure 4B-K**). Track length, net displacement, mean speed, and track straightness varied among stiffness regions, but none showed a consistent monotonic relationship with stiffness (**Figure 4L-O; Figure** S8). Selected pairwise differences in migration speeds and track straightness were detected among stiffness regions, but these variations did not follow a consistent trend with increasing stiffness (**Figure 4N, O; Figure S8B, C**). Net displacement varied across the gradient without a consistent monotonic trend (**Figure 4M; Figure S8A**). Together, these findings indicate that local matrix stiffness is associated with nonlinear variations in cell motility, rather than a uniform increase in migration with increasing stiffness.

**Figure 4.**
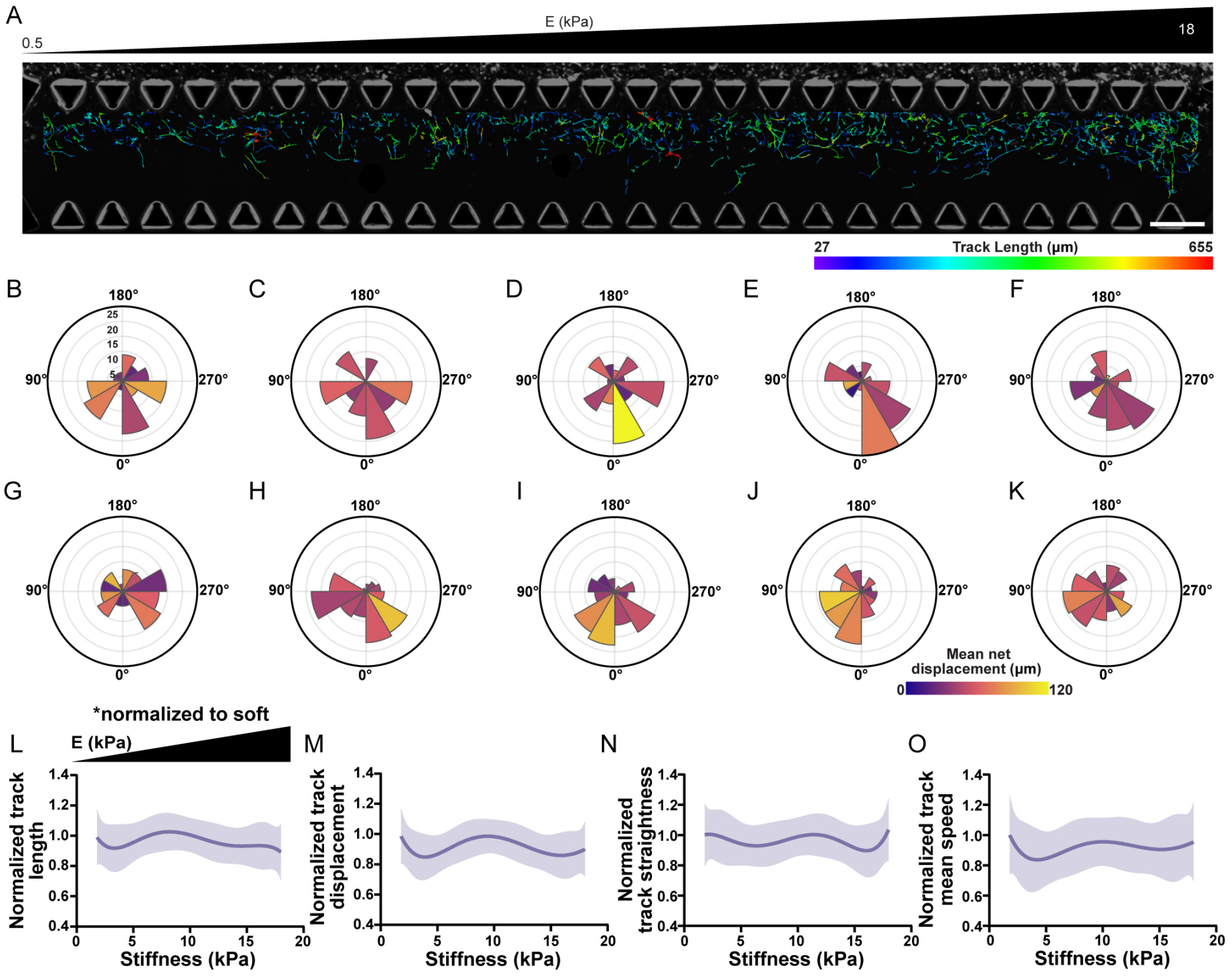
Migration dynamics of metastatic breast cancer cells within 3D stiffness gradient GelMA hydrogels. (A) Representative cell migration trajectories across the stiffness gradient, with the color scale indicating cumulative track length for each tracked cell. (B-K) Rose plots illustrating the directional displacement and mean net displacement of migrating cells across ten consecutive spatial regions along the stiffness gradient, from the softest (B) to the stiffest (K) region. Each rose plot represents a 1,050 µm-wide spatial region, with migration directions grouped into 12 angular sectors of 30° each. The radial length of each sector indicates the percentage of cells migrating in the corresponding direction, while the sector color represents the mean net displacement (µm) of cells within that angular interval. Migration direction was determined from the initial and final positions of individual cell trajectories, with 0° corresponding to downward migration and angles increasing clockwise. (L-O) Quantification of cell migration parameters across the stiffness gradient spanning ∼ 0.5-18 kPa, including (L) track length, (M) track displacement, (N) track straightness, and (O) track mean speed, with all parameters normalized to the softest region in each of the stiffness gradient hydrogels. Data are presented as the mean ± 95% CI (*N = 3; n* = 2333). Scale bar: 500 µm.

### 3.6 YAP and Lamin A/C exhibit distinct spatial relationships with stiffness and invasion depth

To examine mechanosensitive signaling and nuclear lamina composition during invasion, nuclear-to-cytoplasmic YAP ratio and nuclear Lamin A/C intensity were quantified in individual MDA-MB-231 cells across the stiffness gradient and at different invasion depths (**Figure 5; Figure** S9). Nuclear-to-cytoplasmic YAP ratio followed a non-monotonic stiffness-associated profile, increasing toward 16.2 kPa before declining at 18 kPa (**Figure 5C; Figure S9E, F; Table S1**). Cells invading <400 µm exhibited an apparent increase in the ratio with matrix stiffness, whereas those invading >400 µm showed relatively stable ratios across the stiffness gradient (**Figure S9H-K; Table S1**). In contrast, Lamin A/C intensity exhibited a more evident spatial association with invasion depth, with elevated abundance observed among deeply invading cells and not restricted to the stiffest regions (**Figure S9A, B**). Quantification across the stiffness gradient showed a significant increase in Lamin A/C intensity with stiffness, including among cells invading >400 µm, reaching a maximum at ∼16.2 kPa (**Figure 5D, E; Figure S9C, D, G, L, M**). Hoechst and F-actin mean intensities, examined in parallel as acquisition controls, showed smaller and distinct variations across the gradient (**Figure S10**); therefore, spatial acquisition or staining effects cannot be completely excluded. Together, these results show that YAP nuclear localization is more closely associated with local stiffness among proximally invading cells, whereas Lamin A/C abundance varies with both stiffness and invasion depth.

**Figure 5.**
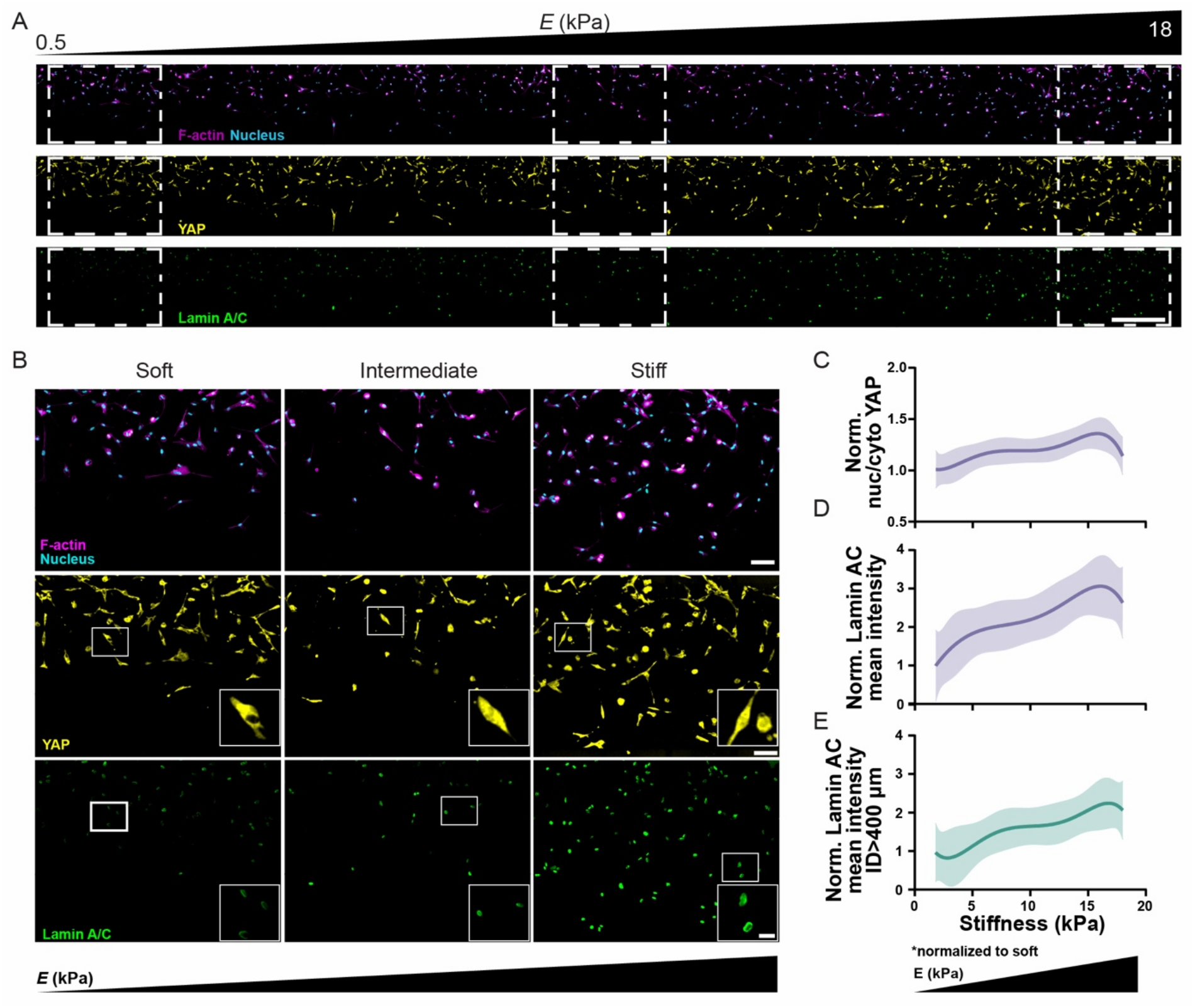
Matrix stiffness-dependent YAP mechanotransduction and Lamin A/C abundance in invading MDA-MB-231 cells. (A) Representative immunofluorescence images showing MDA-MB-231 cells invading across the 3D GelMA stiffness gradient, stained for F-actin (magenta), nuclei (cyan), YAP (yellow), and Lamin A/C (green). Dashed boxes indicate representative soft, intermediate, and stiff regions selected for higher magnification visualization. (B) Higher-magnification images of the corresponding soft, intermediate, and stiff regions indicated in (A), showing F-actin, nuclei, YAP, and Lamin A/C. (C-E) Quantification of nuclear-to-cytoplasmic YAP ratio (C), Lamin A/C mean intensity (D), and (E) Lamin A/C mean intensity at an invasion distance > 400 µm across the stiffness gradient hydrogels. Data in (C-E) are normalized to the softest region and presented as the mean ± 95% CI (*N* = 3; *n* = 2089). Scale bars: 500 µm (A), 100 µm (B) and 20 µm for the insets in the YAP images.

### 3.7 Matrix stiffness is associated with non-linear metabolic pathway enrichment in MDA-MB-231 cells

To determine whether the mechanical regimes associated with different invasion phenotypes were accompanied by distinct transcriptional programs, MDA-MB-231 cells were cultured for five days in microfluidic devices containing uniform soft (∼3 kPa), intermediate (∼8 kPa), and stiff (∼15 kPa) GelMA hydrogels, and analyzed using low-input bulk RNA sequencing (**Figure S3**). The uniform hydrogels enabled cells exposed to defined mechanical conditions to be recovered, which is a challenge in the stiffness gradient system. Unsupervised principal-component analysis and hierarchical clustering did not consistently segregate replicates by stiffness (**Figure S11A; Figure S12A, B**). No genes met the prespecified differential-expression threshold in the stiff-versus-soft comparison, whereas 18 and 1 genes met the threshold in the intermediate-versus-soft and stiff-versus-intermediate comparisons, respectively (**Figure S11B; Figure S12D-F**). Nevertheless, ranked gene set enrichment analysis (GSEA) identified coordinated pathway-level differences among the stiffness conditions. GSEA revealed stiffness-associated differences in metabolic and biosynthetic pathways, including glycolysis, fatty acid metabolism, oxidative phosphorylation, lipid metabolism, amino acid metabolism, and nucleic acid biosynthesis (**Figure 6A-C; Figure S12C**). Relative to soft hydrogels, cells in stiff hydrogels showed positive enrichment of glycolysis/gluconeogenesis, oxidative phosphorylation, fatty-acid metabolism, and peroxisome-associated pathways (**Figure 6A**). The intermediate stiffness hydrogel showed a partially overlapping metabolic profile relative to the soft condition, including enrichment in glycolysis/gluconeogenesis, fatty-acid metabolism, branched-chain amino acid degradation, and peroxisome-associated pathways (**Figure 6B**). However, the comparison between the stiff and intermediate conditions did not continue this progressive trend. Several fatty acid, nucleotide, and biosynthetic pathways were relatively enriched in the intermediate stiffness condition, indicating that this stiffness was not simply transitional between low and high stiffnesses (**Figure 6C**).

**Figure 6.**
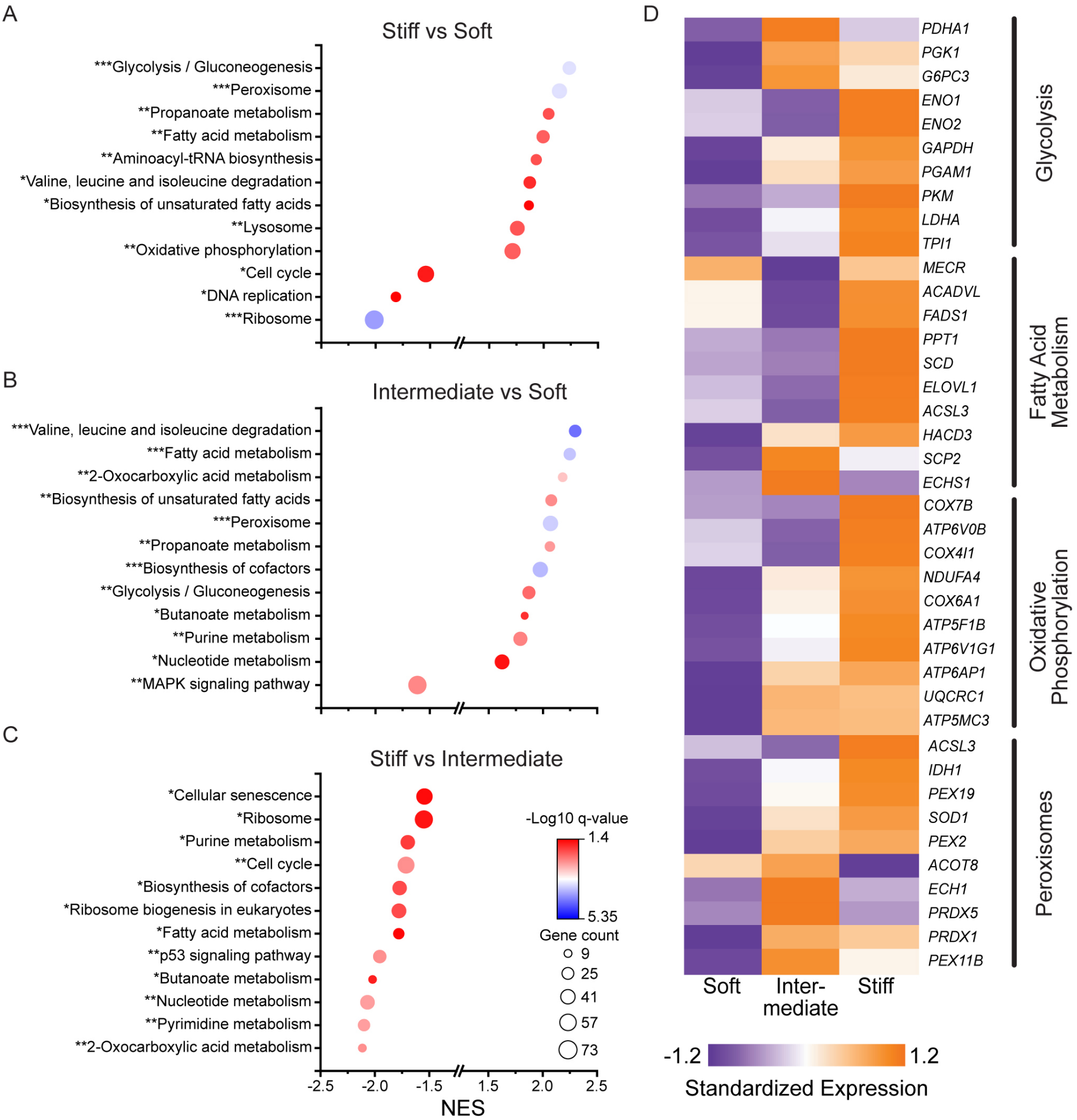
Matrix stiffness is associated with non-linear metabolic pathway enrichment in MDA-MB-231 cells. (A-C) Gene Set Enrichment Analysis showing the enriched KEGG pathways under increased matrix stiffness, comparing (A) stiff versus soft, (B) intermediate versus soft, and (C) stiff versus intermediate hydrogel conditions. The normalized enrichment score (NES) indicates the direction and magnitude of pathway enrichment, bubble size represents the gene count, and bubble color represents −log10-transformed q-value. (D) Heatmaps illustrate stiffness-dependent expression changes in genes involved in core energy-producing metabolic pathways, including glycolysis, fatty-acid metabolism, oxidative phosphorylation and peroxisome pathway, across soft, intermediate, and stiff conditions (*N = 4*). Statistical significance of pathway enrichment is indicated as \**q* < 0.05, \*\**q* < 0.01, and \*\*\**q* < 0.001.

Similarly, comparison amongst all three stiffnesses revealed coordinated but condition-specific patterns among selected genes involved in glycolysis, fatty-acid metabolism, oxidative phosphorylation, and peroxisome-associated processes (**Figure 6D**). Several glycolytic and oxidative-phosphorylation genes showed higher standardized expression under high versus low stiffness, while other genes showed higher standardized expression at intermediate stiffness or varied non-monotonically across the three stiffnesses. Together, these findings identify a non-linear association between stiffness and metabolic gene expression programs. Because these measurements were obtained from bulk RNA collected across each uniform hydrogel stiffness and do not directly measure metabolic activity, they identify candidate stiffness-associated pathways rather than demonstrating functional metabolic reprogramming.

Beyond metabolic pathways, similar comparisons across all three stiffness conditions revealed distinct, condition-specific expression patterns among selected genes associated with ECM remodeling, focal adhesion signaling, invadopodia formation, mechanotransduction, integrin-mediated ECM interactions, and epithelial-to-mesenchymal transition (EMT) (**Figure S13**). Several genes involved in these processes exhibited higher expression under stiff vs. soft, while others showed preferential expression at intermediate stiffness or non-monotonic patterns across the three conditions. These results suggest a non-linear association between matrix stiffness and transcriptional programs associated with cell-ECM interactions, mechanosensing, and invasive behavior.

### 3.8 PDHA1 and MECR are elevated among deeply invading cells in the stiffest regions of the gradient

Building on the metabolic gene programs identified in the uniform stiffness hydrogels, PDHA1 and MECR fluorescence intensities were mapped in MDA-MB-231 cells across the continuous stiffness gradient system (**Figure 7A, B**). PDHA1 encodes the catalytic E1α subunit of the pyruvate dehydrogenase (PDH) complex, which links pyruvate metabolism to mitochondrial acetyl-CoA production. [69] MECR encodes mitochondrial trans-2-enoyl-CoA reductase, a key enzyme in mitochondrial fatty acid synthesis (mtFAS) that contributes to lipoic acid biosynthesis and supports the activity of mitochondrial dehydrogenase complexes, including the pyruvate dehydrogenase complex. [70, 71] These two proteins were therefore examined as functionally connected components of mitochondrial metabolism relevant to the pathways identified by RNA sequencing.

**Figure 7.**
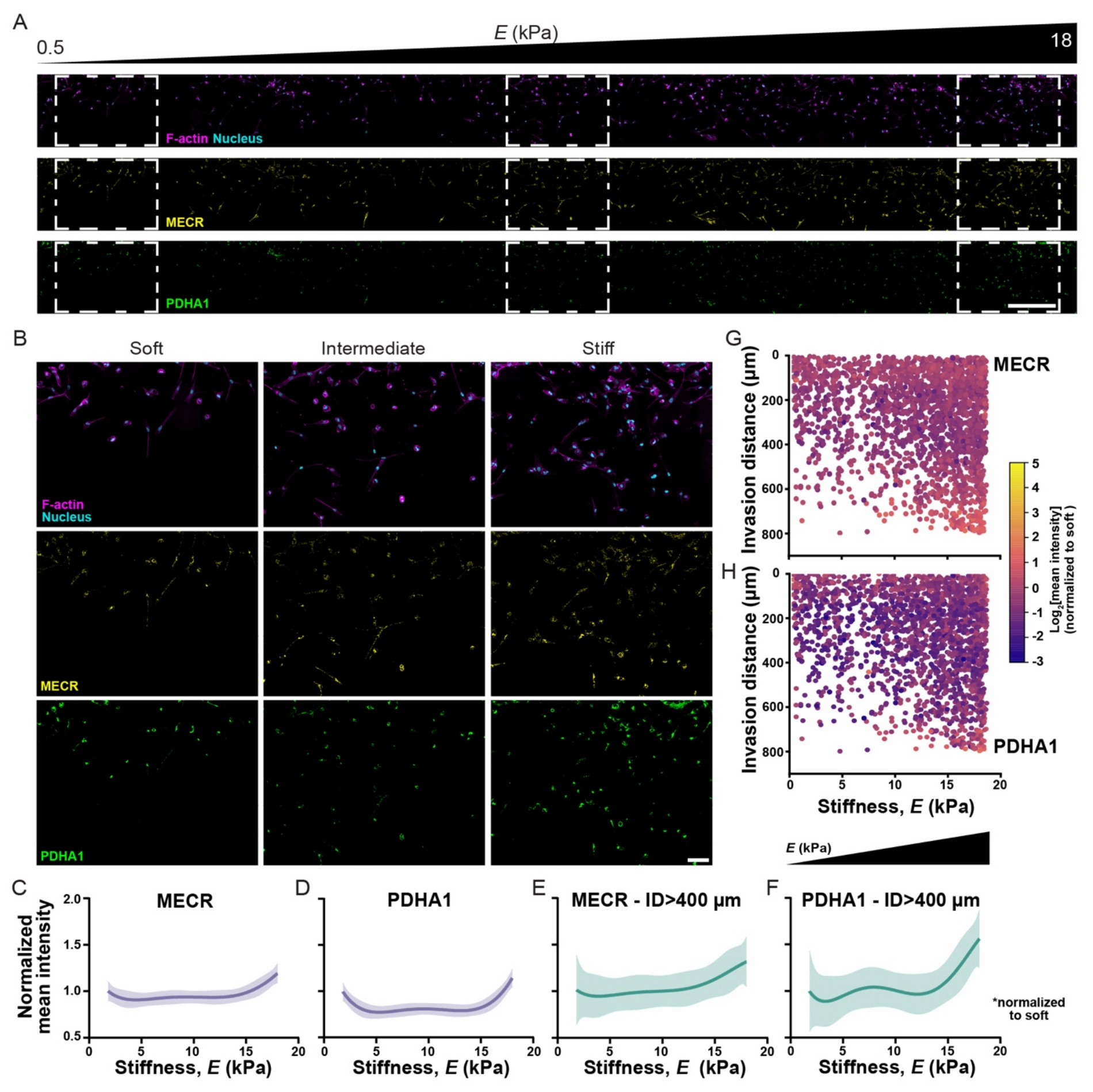
Spatial distribution of PDHA1 and MECR during MDA-MB-231 cell invasion across the stiffness gradient. (A) Representative immunofluorescence images showing the spatial distribution of PDHA1 and MECR. (B) Representative high magnification immunofluorescence images of cells within soft, intermediate and stiff regions of the gradient hydrogel. F-actin (magenta) and nuclei (cyan) were used to visualize cell morphology and spatial localization, while PDHA1 (green) and MECR (yellow) were used to assess the distribution of these metabolic proteins. (C-F) Quantification of (C) MECR mean intensity and (D) PDHA1 mean intensity across the stiffness gradient, together with (E) MECR and (F) PDHA1 mean intensities in cells located at an invasion distance > 400 µm across the stiffness gradient. (G, H) Single-cell distribution of (G) MECR and (H) PDHA1. Individual data points represent single-cell measurements (G, H). Data in (C-F) are normalized to the softest region and are presented as the mean ± 95% CI (*N* = 4; *n* = 2253). Scale bars: 500 µm (A) and 100 µm (B).

Both PDHA1 and MECR exhibited similar non-linear distributions across the invasion landscape. Across the full invading population, their intensities initially decreased at the soft end of the gradient, remained relatively stable between approximately 5 and 15 kPa, and increased toward the stiffest regions (∼15-18 kPa; **Figure 7C, D; Figure S14C, D; Table S1**). Mapping PDHA1 and MECR intensities against invasion distance and local matrix stiffness further revealed heterogeneous distributions across the invasion landscape, with elevated signals observed in subsets of cells reaching greater invasion distances (**Figure 7G, H**). To further examine these patterns in relation to invasion depth, PDHA1 and MECR intensities were analyzed separately in cells located <400 µm and >400 µm from the cell-gel interface. An increase in fluorescence intensity toward the stiffest end of the gradient was observed in cells invading beyond 400 µm, particularly for PDHA1 (**Figure 7E, F; Figure S14A, B, E-H; Table S1**). Together, these observations suggest that PDHA1 and MECR abundance varies across the invasion landscape, with elevated signals among deeply invading cells in the stiffest regions. However, these protein abundance measurements do not establish pyruvate dehydrogenase activity, mitochondrial fatty acid synthesis, or metabolic flux.

## 4 Discussion

Here we developed a microfluidic GelMA hydrogel platform incorporating a continuous stiffness gradient (∼0.5-18 kPa) to investigate cancer cell invasion within a mechanically heterogeneous environment. Cells invade orthogonally to the gradient, allowing invasion at different local stiffnesses to be compared within a single device. MDA-MB-231 cells exhibited greater invasion depths in stiffer regions of the gradient. However, invasion profiles differed among cell lines, and migration dynamics and molecular markers did not show a uniform response to increasing stiffness.

The greater invasion of MDA-MB-231 cells into stiffer regions is consistent with previous studies linking ECM stiffening to breast cancer invasion and integrin-mediated signaling. [14, 72] Nevertheless, cell invasion in 3D matrices is also influenced by network mesh size, matrix degradability, and cellular traction forces. [20, 73] In this study, lyophilized GelMA samples showed smaller apparent voids in regions corresponding to higher stiffness. However, as these measurements were obtained from lyophilized samples, they do not establish pore dimensions or cellular confinement in hydrated gels. Because stiffness was varied through crosslinking, the observed invasion patterns cannot be attributed to elastic modulus independently of other matrix properties.

The distinct invasion profiles observed among the cancer cell lines further indicate that responses to the same mechanical environment are cell-line dependent. HCT116 cells showed deeper invasion in stiffer regions, similar to MDA-MB-231 cells, whereas MCF-7 cells remained largely confined to the cell-gel interface and CAL-27 cells invaded across a broader stiffness range. These observations are consistent with previous studies using stiffness-tunable and spatially patterned GelMA hydrogels, which demonstrated distinct migratory and invasion behaviors of MDA-MB-231 and MCF-7 breast cancer cells in 3D environments. [74, 75] These differences may reflect variations in intrinsic MMP activity and proteolytic matrix remodeling capacity, as previous studies have demonstrated MMP-dependent invasion in MDA-MB-231 cells, contrasting with the limited invasion capacity of MCF-7 cells, [76] and implicated MMP-9 in HCT116 and CAL-27 invasion. [77, 78] However, the extent to which MMP activity contributes to the observed differences remains unclear, as it was not directly compared across the cell lines.

Matrix remodeling appeared to contribute to MDA-MB-231 invasion, as inhibition of MMP activity using GM6001 reduced invasion across the gradient. The largest absolute reduction occurred in stiff regions, where untreated invasion was greatest. However, the invasion was not completely abolished. This residual invasion may reflect incomplete inhibition of proteolysis or the contribution of additional migration mechanisms. Furthermore, EdU analysis showed no corresponding increase in proliferation with local stiffness at day 5, although this does not exclude earlier differences in cell division.

Although invasion depth increased toward the stiffest regions, live-cell tracking revealed no corresponding monotonic increase in cell motility. Track length, net displacement, mean speed, and track straightness exhibited nonlinear variations across the gradient, while migration directions remained heterogeneous. Invasion depth reflects the distribution reached over several days, whereas the tracking measurements sampled a 24-hour interval on day 5. Longitudinal tracking throughout the invasion period would be required to determine how individual migration trajectories contribute to the final invasion distribution.

Nuclear sphericity decreased with increasing stiffness, while cell and nuclear volumes and cell sphericity exhibited no consistent monotonic relationships. The nucleus represents a major physical constraint during migration through confined matrices, and its ability to deform can influence cell passage through restrictive spaces. [20, 79] The altered nuclear shapes observed here are consistent with deformation during invasion. However, nuclear shape alone does not establish the magnitude of mechanical stress experienced by individual cells or whether nuclear deformation directly facilitates invasion.

YAP and Lamin A/C exhibited distinct spatial relationships with stiffness and invasion depth, suggesting that nuclear mechanosensitive responses are not uniformly regulated across the invasion landscape. YAP nuclear-to-cytoplasmic ratios generally increased with stiffness before declining toward the stiffest region, with a more pronounced stiffness-associated response among cells located within 400 µm of the interface. YAP ratios remained relatively stable among more deeply invading cells, while Lamin A/C intensity increased with stiffness and was elevated among subsets of deeply invading cells. These differing profiles suggest that YAP localization and nuclear lamina abundance may not vary in parallel during 3D invasion. Although YAP and nuclear lamins have established roles in mechanotransduction and nuclear mechanics, [23, 27, 79] the present measurements do not establish YAP transcriptional activity or changes in nuclear stiffness.

Beyond these mechanical and structural responses, the transcriptional analysis identified stiffness-associated differences in metabolic and biosynthetic pathways. Glycolytic and oxidative phosphorylation gene sets were enriched in stiff relative to soft hydrogels, whereas several lipid and biosynthetic pathways were relatively enriched at intermediate stiffness. Thus, metabolic gene expression did not scale uniformly with stiffness. These pathways support energy production and biosynthesis in cancer cells, [80] but the functional consequences of the observed transcriptional differences remain unresolved.

The spatial distributions of PDHA1 and MECR provided complementary protein-level observations within the continuous stiffness gradient. Both proteins exhibited nonlinear intensity profiles, with relatively stable intensities across intermediate stiffness values and increases toward the stiffest regions. Elevated signals were also observed among subsets of cells reaching greater invasion distances, particularly within intermediate-to-high stiffness regions. MECR-dependent mitochondrial fatty acid synthesis supports lipoic acid biosynthesis and the function of mitochondrial dehydrogenase complexes, providing a biochemical rationale for examining PDHA1 and MECR together; however, RNA sequencing and protein mapping were performed in uniform and gradient hydrogels, respectively, and do not establish direct correspondence between transcriptional changes and protein abundance in the same cells. [70, 71] Furthermore, PDHA1 and MECR intensities do not directly measure pyruvate dehydrogenase activity, mitochondrial fatty acid synthesis, or metabolic flux. Functional metabolic measurements and targeted perturbation of PDHA1 or MECR would be required to establish their involvement in stiffness-associated invasion.

## Conclusion

We developed a microfluidic GelMA stiffness gradient hydrogel platform spanning tumor-relevant mechanics to spatially resolve cancer cell invasion within a continuous 3D mechanical environment. Cancer cell lines displayed distinct invasion profiles, with MDA-MB-231 cells invading farther in stiffer regions despite the absence of a monotonic increase in short-term motility. This spatial pattern was accompanied by an MMP-linked component of invasion, lower nuclear sphericity, distinct YAP and Lamin A/C profiles, and non-linear metabolic transcriptional programs and protein-abundance profiles. The platform therefore enables local matrix mechanics to be related to heterogeneous invasive and molecular states within the same construct and provides a basis for future functional studies of mechanotransduction and metabolic adaptation during cancer invasion.

Overall, these findings highlight the value of spatially resolved approaches for investigating cancer cell invasion within mechanically heterogeneous environments. By mapping invasion and associated cellular responses across a continuous range of matrix properties, the platform enables nonlinear and heterogeneous responses to be examined within a single device. This approach can guide future mechanistic studies of how cancer cells respond to local matrix environments and enable the evaluation of interventions whose effects may vary across diverse matrix environments.

## Author contributions

J.L.Y., A.P., and M.K. conceptualized the project and wrote and revised the manuscript. J.L.Y. and A.P. supervised data collection and analysis. M.K. conducted most of the experiments and data analysis. A.R.S., S.A.V., J.V., H.H.S., J.B., and S.S. assisted with bench experiments.

H.T.O. and S.A.V. also contributed to image and data analysis. J.Z. and A.R.S. assisted with the RNA-seq experiments and analysis. J.N. contributed to data analysis and revision of the manuscript. J.H.J., Y.H., and H.H.S. contributed to the synthesis and characterization of GelMA.

S.M. and Y.S.C. supported the fabrication of stiffness gradient hydrogels and contributed to discussions. K.S.L. supplied the light-sensitive photoinitiator system and contributed to discussions. J.L.Y. and A.P. provided funding.

## Acknowledgements

We extend our gratitude to Jennifer Marlena [Mechanobiology Institute (MBI), National University of Singapore (NUS)] for the illustrations; Huan Ting Ong, Md Faris H. Ramli, Ranmadusha M. Hengst, Swathi Kumar, Raageshwari D/O Arulselvam, Hatice Z. M. Holuigue, Dixiao Chen, Xingyu Shen, Anwesha Guru, Jashan Preet Singh, Kottpalli Vidhipriya, Celestine Z. Ho, Yan Jie, Yusuke Toyama, (MBI, NUS), and Eliza Fong (BME, NUS) for valuable discussions and technical advice; Li Yixuan, Jia Wen Nicole, and Andrew Holle (MBI, NUS) for supplying the NES-GFP MDA-MB-231 cell line used for live imaging experiments and CAL-27 cell line, as well as access to Zeiss CellDiscoverer 7 microscope; Song Xiao and Chwee Teck Lim (MBI, NUS) for supplying the MDA-MB-231 cell line and MCF-7 cell line; and to Joachim P. Spatz (MPI-MR) for providing valuable resources and discussions. We thank the MBI Wet Lab, Microfabrication, and High-throughput Molecular Genetics (HMG) cores for facilities and technical support; and the Singapore Microscopy and Bioimaging Analysis (SiMBA, MBI) core for access to microscopy and data processing facilities.

During the preparation of this work, the authors used ChatGPT in order to provide coding assistance, feedback on content organization, and improving grammar and readability of the manuscript. After using this tool/service, the authors reviewed and edited the content as needed and take full responsibility for the content of the published article.

## Data availability

Raw and processed RNA-sequencing data have been deposited in the GEO under accession GSE353072. Analysis codes are available at https://github.com/onghuiting/3D_measurement_of_cell_and_nucleus. Additional data are available from the corresponding author upon reasonable request.

## Table of contents

A microfluidic platform incorporating a continuous gelatin methacryloyl stiffness gradient enables spatially resolved analysis of cancer cell invasion across tumor-relevant mechanics. Different cancer cell lines exhibit distinct invasion profiles. In MDA-MB-231 cells, invasion is accompanied by spatial variations in mechanosensitive markers and metabolic protein abundance, revealing heterogeneous, non-monotonic responses that may be overlooked in conventional uniform-stiffness hydrogel models.

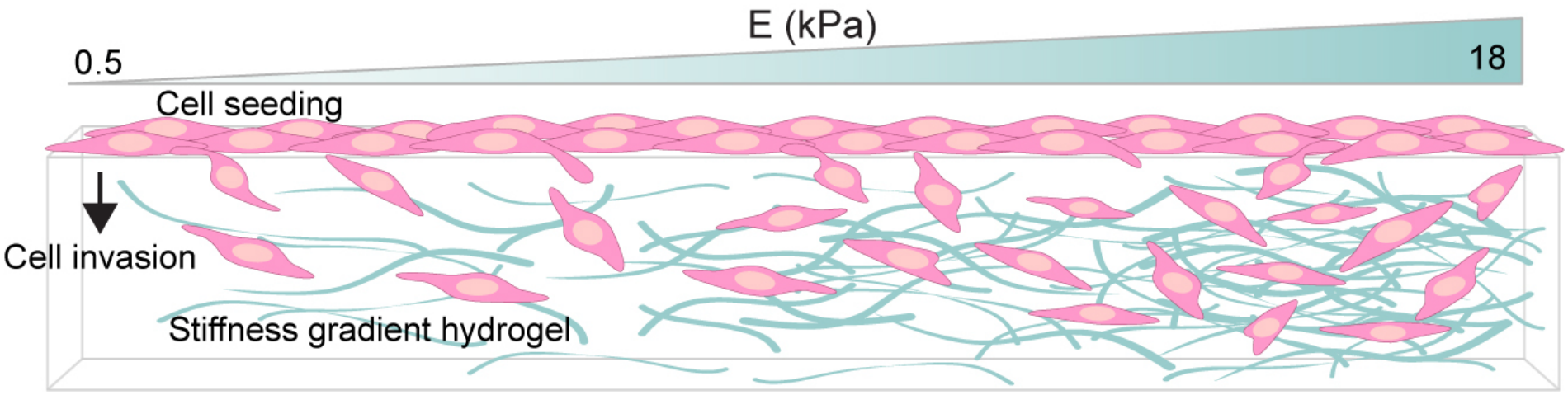

## Supplementary materials

**Figure S1.**
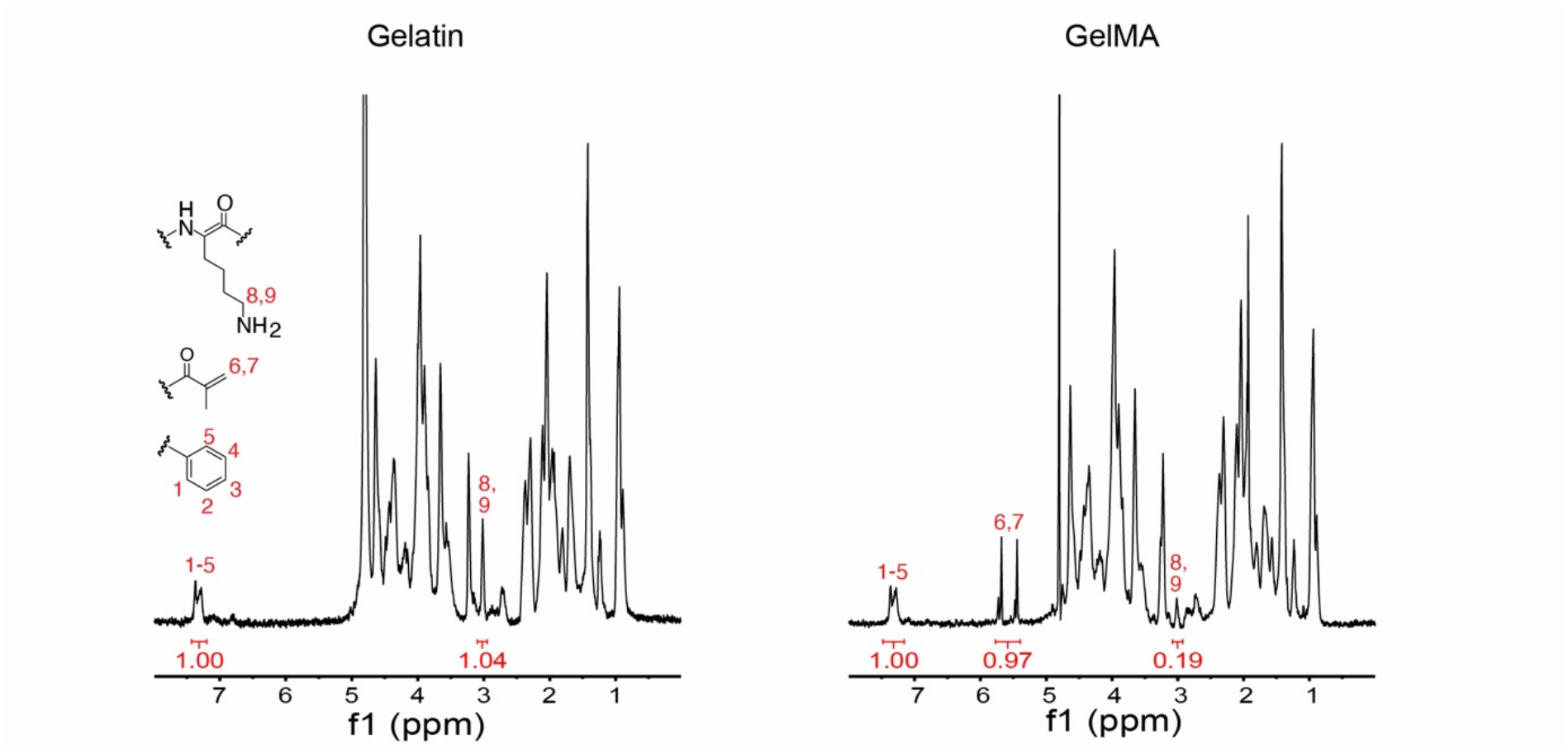
GelMA characterization. Representative ^1^H-NMR spectra of native gelatin (left) and GelMA (right) acquired in D_2_O. The emergence of characteristic vinyl proton signals in the GelMA spectrum confirms successful incorporation of methacryloyl groups. The lysine methylene resonance at ∼2.9 ppm was used as an internal reference to estimate the degree of functionalization.

**Figure S2.**
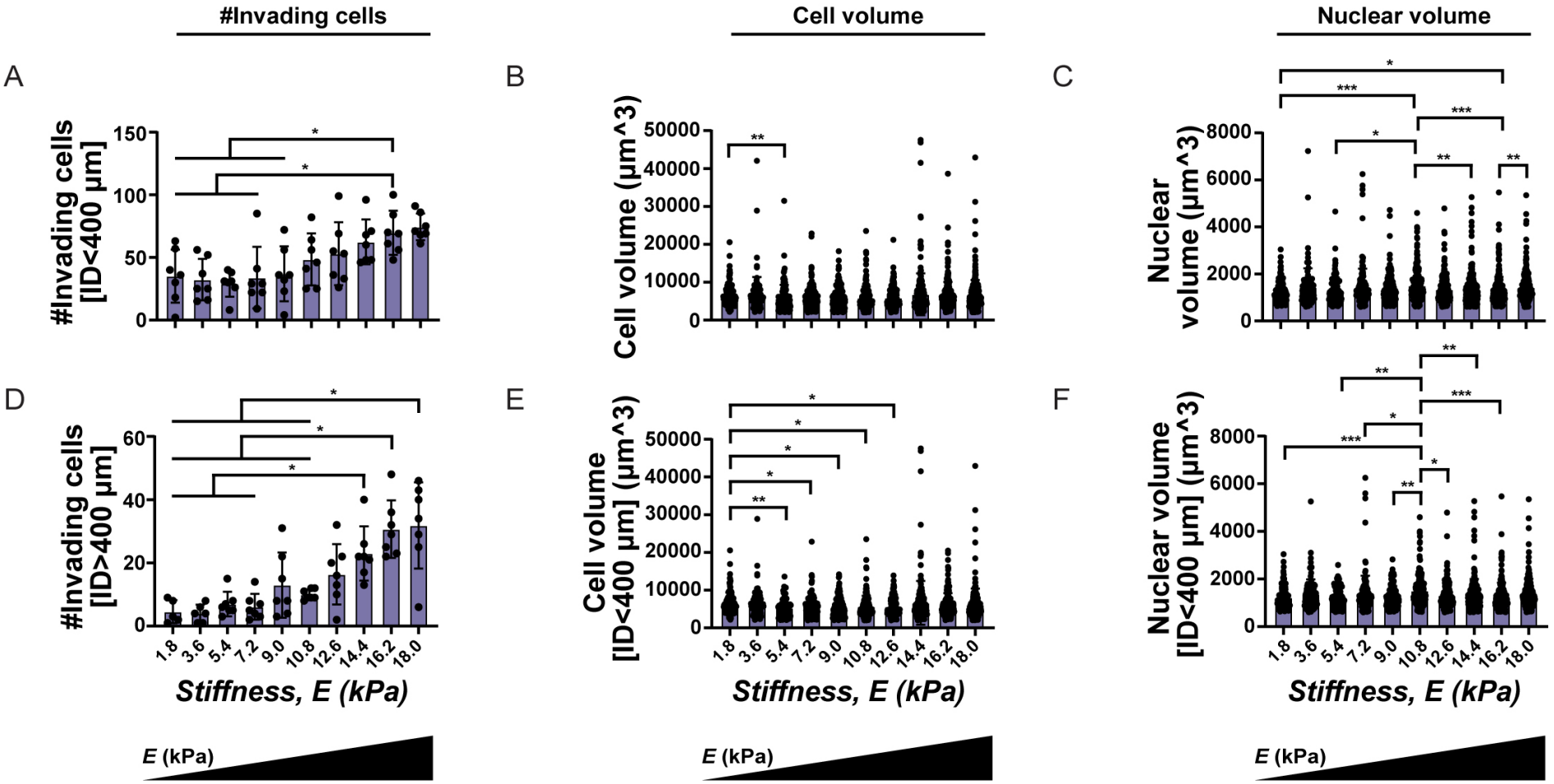
Invasion and morphology of invading MDA-MB-231 cells across the stiffness gradient. (A-C) Quantification of (A) the number of invading cells within invasion distance (ID) <400 μm, (B) cell volume, and (C) nuclear volume across the stiffness gradient. (D-F) Corresponding quantification of (D) number of invading cells within ID >400 μm, (E) cell volume within ID <400 μm, and (F) nuclear volume within ID <400 μm. Statistical comparisons among stiffness regions were performed using one-way ANOVA, followed by Tukey’s multiple-comparisons test. Statistical significance is indicated as \**p* < 0.05, \*\**p* < 0.01, and \*\*\**p* < 0.001. Individual data points represent independent biological replicates for invading cells (A, D) and single-cell measurements (B, C, E, F). Data are mean ± SD. *N* = 7; *n* = 4342 (A, D), and *N* = 3; *n* = 2089 (B, C, E, F).

**Figure S3.**
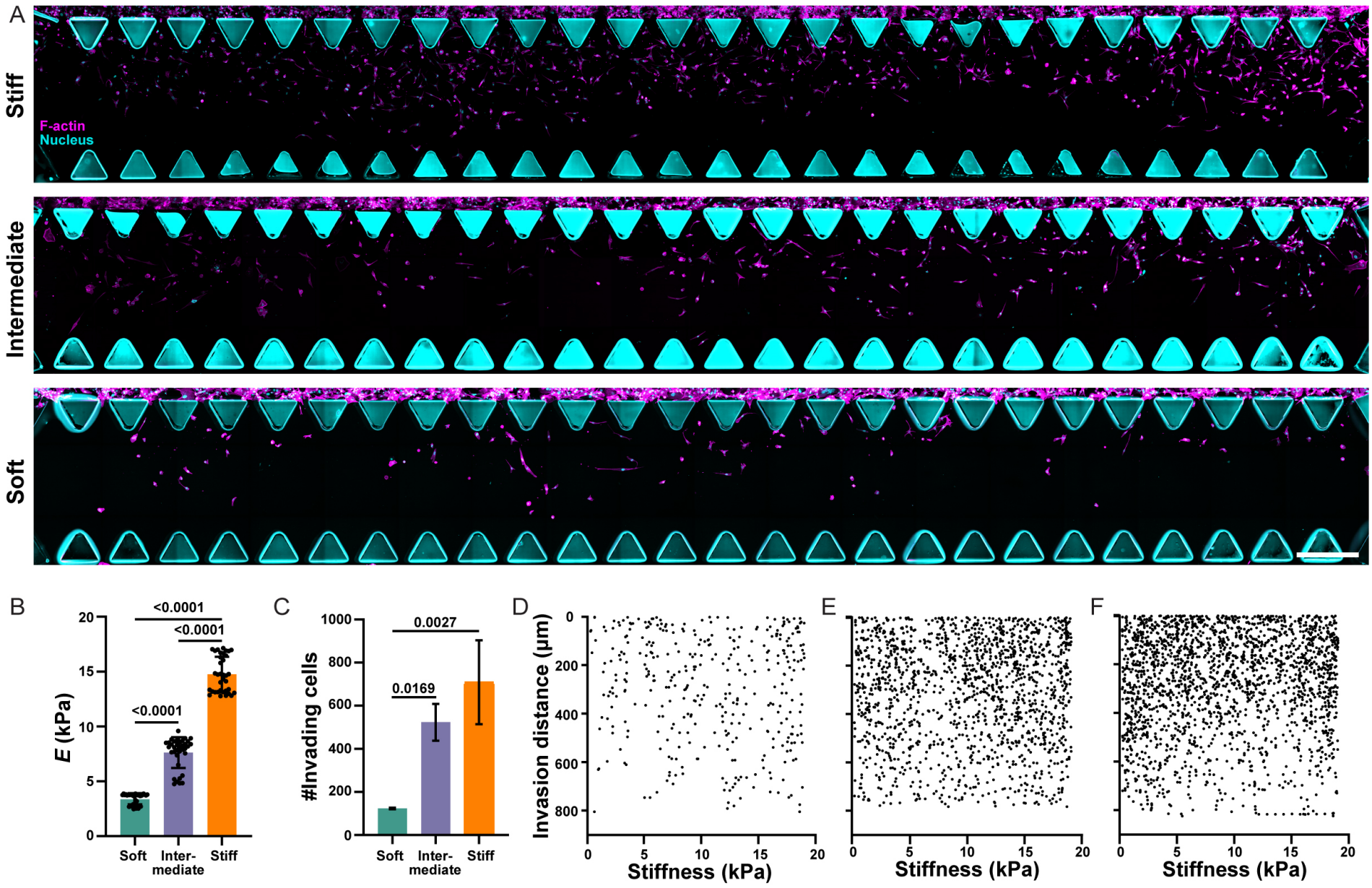
Breast cancer cell invasion in discrete-stiffness GelMA hydrogels within a microfluidic platform. (A) Representative immunofluorescence images showing MDA-MB-231 cells invading into GelMA discrete stiffness hydrogels (F-actin, magenta; nuclei, cyan). (B) Young’s modulus of the fabricated discrete stiffness GelMA hydrogels. (C) Quantification of the average number of invading cells across the discrete stiffness hydrogels. (D-F) Spatial distribution of invading cells across soft (D), intermediate (E), and stiff (F) discrete stiffness hydrogels. Statistical comparisons among stiffness conditions were performed using one-way ANOVA, followed by Tukey’s multiple-comparisons test. Individual data points represent single measurements. Data are mean ± SD (B, C). *N* = 3; *n* = 39 (Soft; B), 36 (Intermediate; B), 36 (Stiff; B), 370 (D), 1570 (E), and 2129 (F). Scale bars: 500 µm.

**Figure S4.**
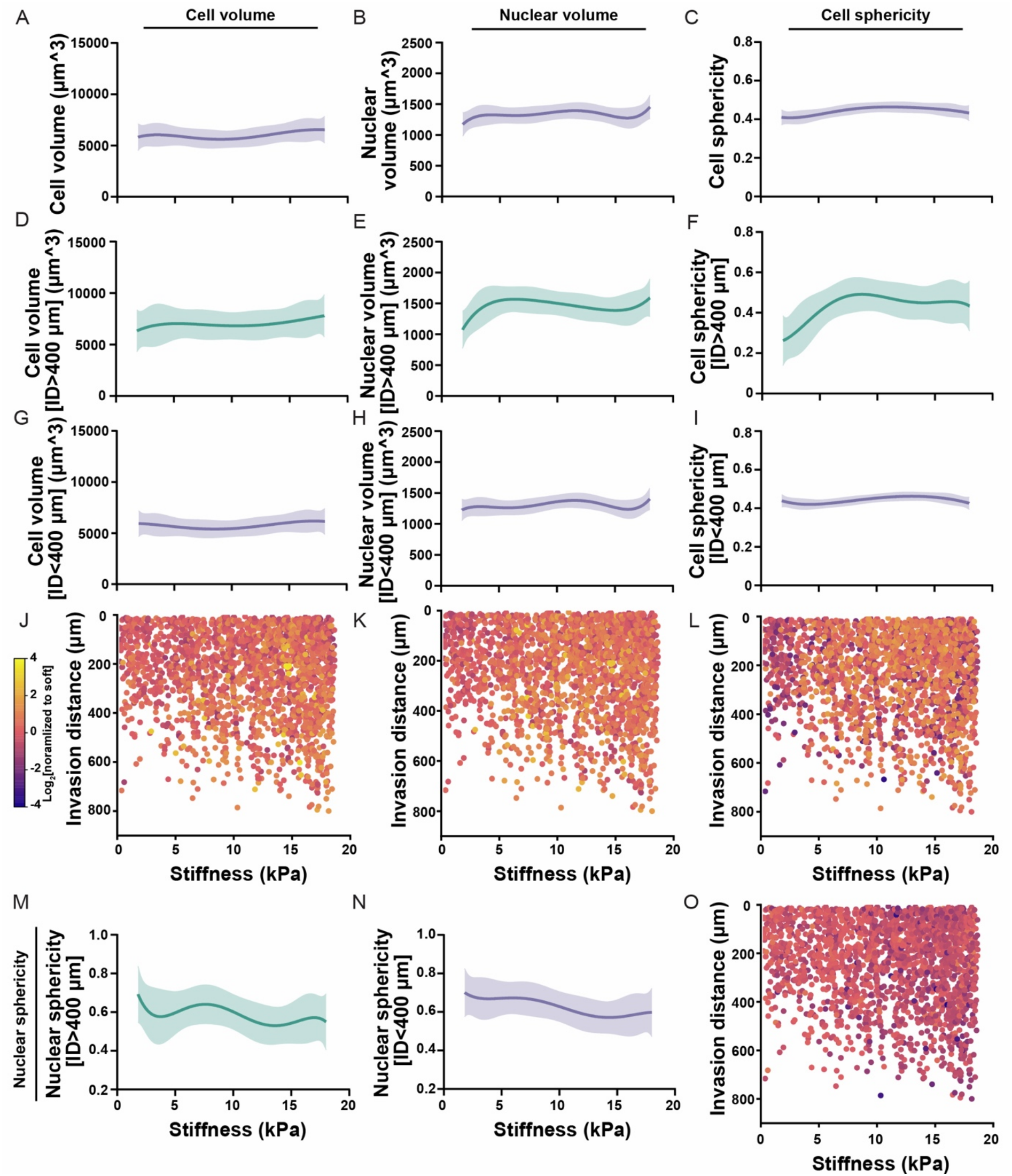
Quantitative analysis of morphological features of invading MDA-MB-231 cells across the 3D stiffness gradient. (A-C) Quantification of (A) cell volume, (B) nuclear volume, (C) cell sphericity across the gradient. (D-F) Quantification of (D) cell volume for the cells within ID > 400 μm, (E) nuclear volume for the cells within ID > 400 μm, and (F) cell sphericity for the cells within ID > 400 μm across the gradient. (G-I) Quantification of (G) cell volume for the cells within ID < 400 μm, (H) nuclear volume for the cells with ID < 400 μm, and (I) cell sphericity for the cells within ID < 400 μm across the gradient. (J-L) Spatial distribution of (J) cell volume, (K) nuclear volume, and (L) cell sphericity across the gradient. (M-O) Quantification of nuclear sphericity for the cells within (M) ID > 400 μm and (N) ID < 400 μm. (O) Spatial distribution of nuclear sphericity across the gradient. Data are presented as the mean ± 95% CI (A-I, M, N). Individual data points represent single-cell measurements (J-L, O). *N* = 3; *n* = 2089.

**Figure S5.**
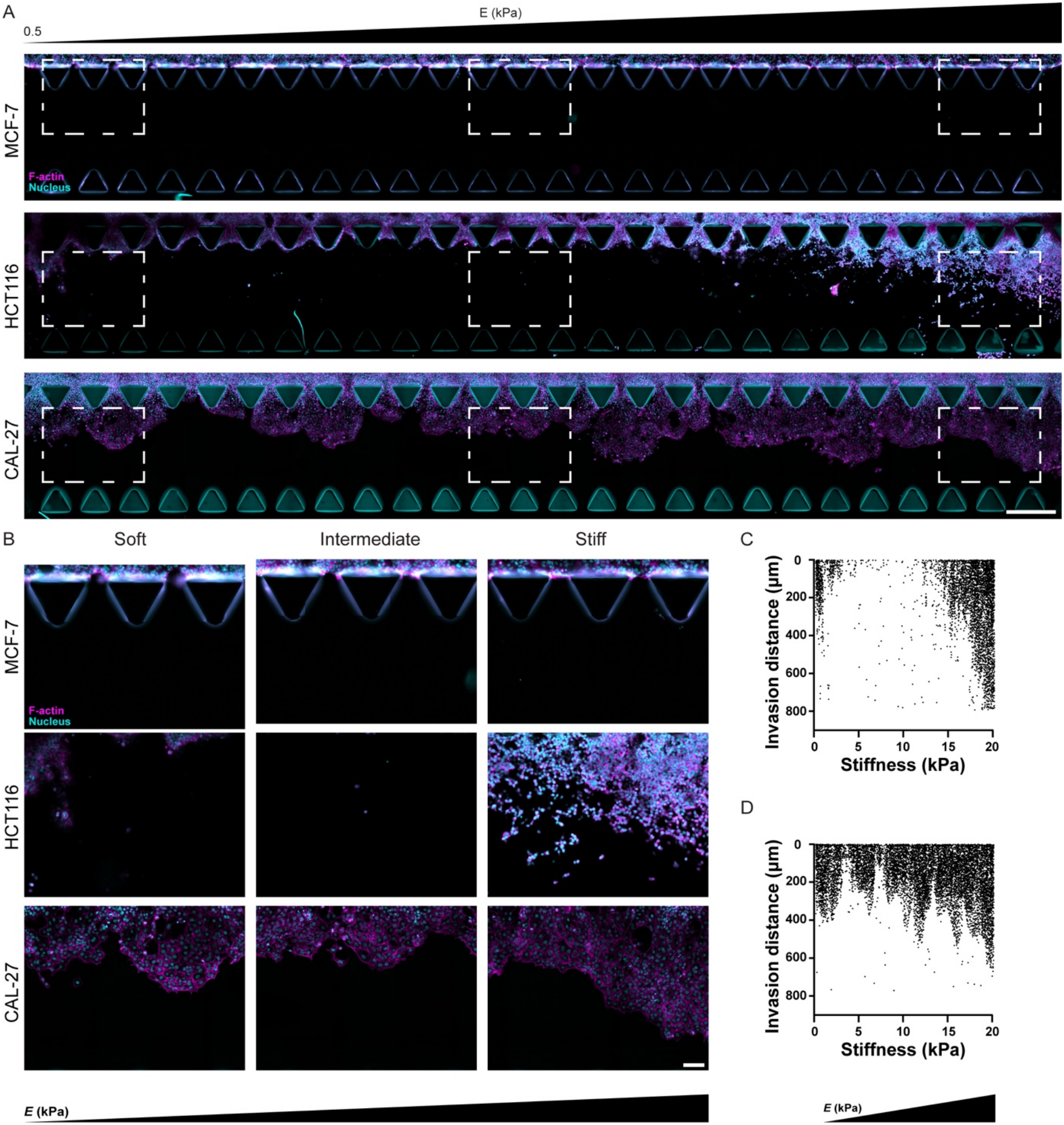
Cancer cell invasion behavior within 3D stiffness gradient GelMA hydrogels. (A, B) Representative immunofluorescence images illustrating cytoskeletal architecture (F-actin, magenta) and nuclei (cyan) to visualize and evaluate invasion of MCF-7, HCT116, and CAL-27 cells across the stiffness gradient. (C, D) Spatial distribution of (C) HCT116 and (D) CAL-27 cells across the gradient. Individual data points represent single-cell measurements (C, D). *N* = 3; *n* = 4304 (C) and 8683 (D). Scale bar: 500 µm (A) and 100 µm (B).

**Figure S6.**
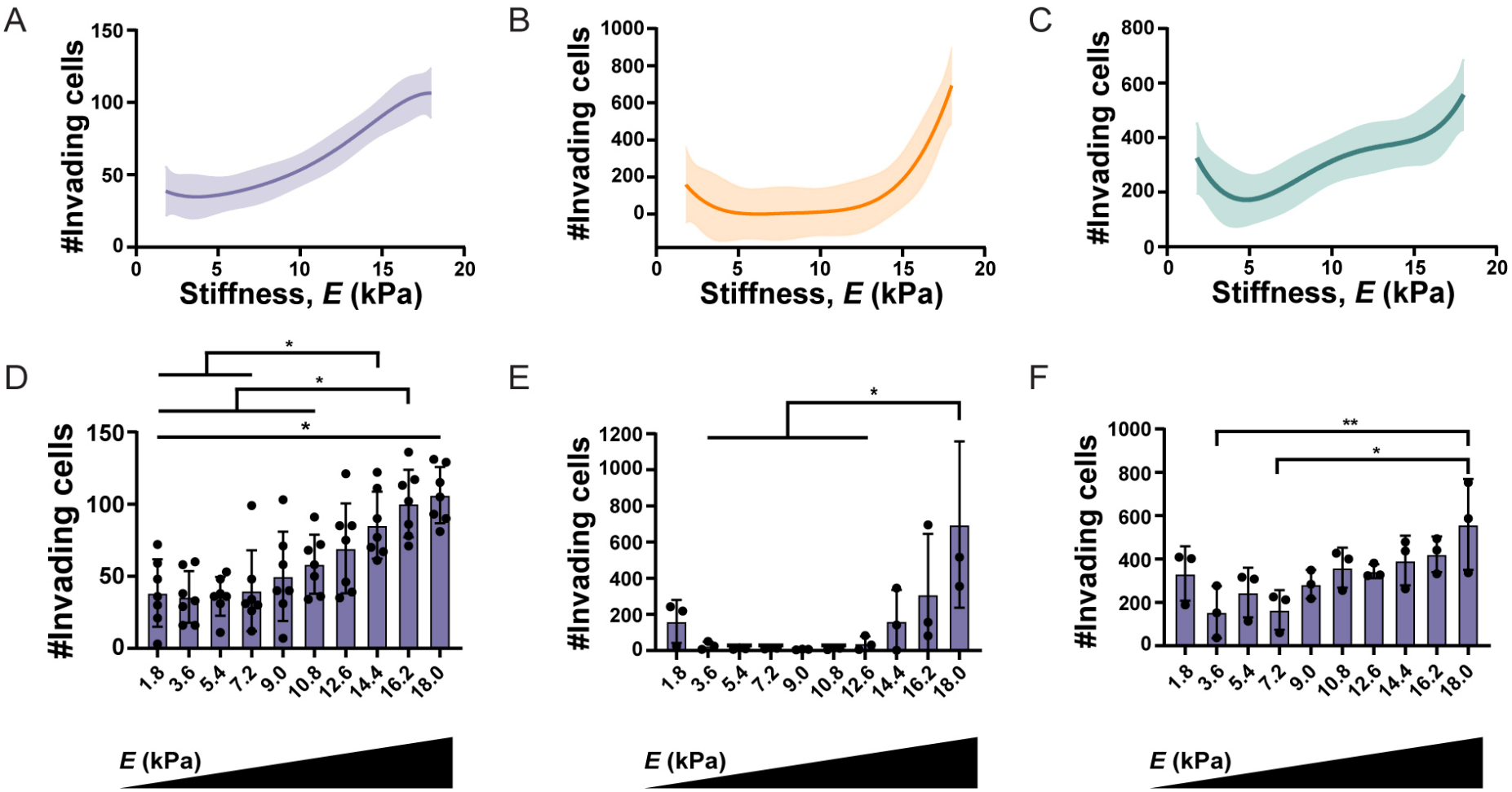
Cancer cell invasion in 3D stiffness gradient hydrogels. (A-C) Quantification of the average number of invading (A) MDA-MB-231 (*N* = 7; *n* ≥ 500), (B) HCT116 (*N* = 3; *n* > 680), and (C) CAL-27 (*N* = 3; *n* > 2800) cells across the stiffness gradient hydrogels. (D-F) Quantification of the number of invading (D) MDA-MB-231, (E) HCT116 and (F) CAL-27 cells across the gradient, showing the statistically significant differences among the stiffness groups. Statistical comparisons among stiffness regions were performed using one-way ANOVA, followed by Tukey’s multiple-comparisons test. Individual data points represent independent biological replicates for invading cells (D-F). Data are mean ± 95% CI (A-C) and mean ± SD (D-F). Statistical significance is indicated as \**p* < 0.05, \*\**p* < 0.01, and \*\*\**p* < 0.001. *N* = 7; *n* = 4342 (A, D), *N* = 3; *n* = 4304 (B, E) and 8683 (C, F).

**Figure S7.**
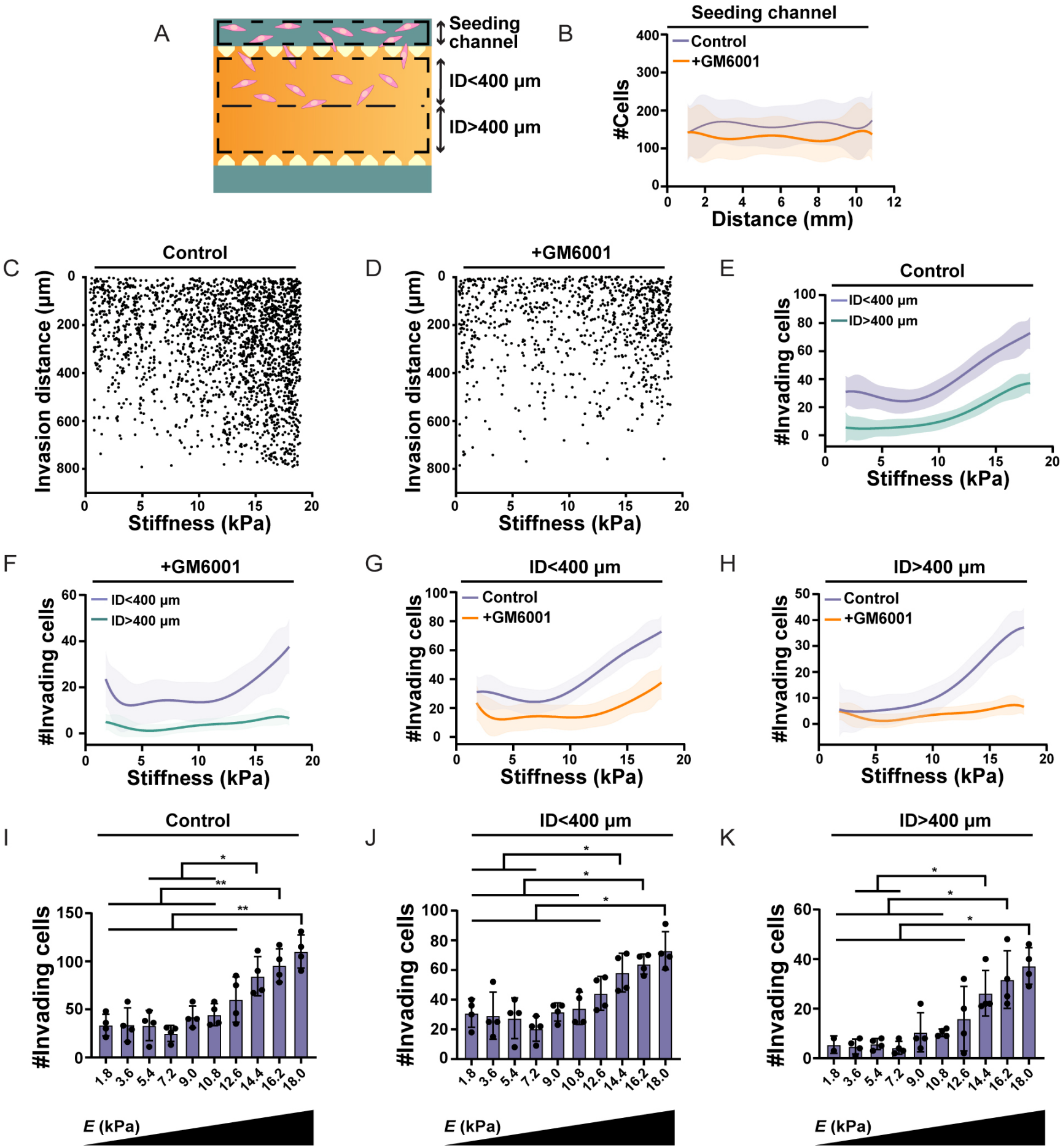
Effect of GM6001 treatment on invasion of MDA-MB-231 cells across GelMA stiffness gradient hydrogels. (A) Schematic illustration of the microfluidic device showing the cell seeding channel and hydrogel region, with invading cells categorized according to invasion distance (ID) into ID < 400 μm and ID > 400 μm. (B) Spatial distribution of cell numbers along the seeding channel under control and GM6001-treated conditions. (C, D) Spatial distribution of invading cells across the stiffness gradient under (C) control and (D) GM6001-treated conditions, showing cell positions as a function of local matrix stiffness and invasion distance. (E, F) Number of invading cells as a function of matrix stiffness for cells within ID < 400 μm and ID > 400 μm under (E) control and (F) GM6001-treated conditions. (G, H) Comparison of invading cell numbers between control and GM6001-treated conditions across the stiffness gradient for cells within (G) ID < 400 μm and (H) ID > 400 μm. (I-K) Quantification of invading cell numbers under control conditions across ten regions of the stiffness gradient for (I) all invading cells, (J) cells within ID < 400 μm, and (K) cells within ID > 400 μm. Statistical comparisons among stiffness regions were performed using one-way ANOVA, followed by Tukey’s multiple-comparisons test. Significant differences among the stiffness regions were observed under control conditions, whereas no statistically significant differences among the stiffness regions were detected in GM6001-treated samples. Statistical significance is indicated as \**p* < 0.05, \*\**p* < 0.01, and \*\*\**p* < 0.001. Individual data points represent independent biological replicates for invading cells (I-K) and single-cell measurements (C-D). Data are mean ± 95% CI (B, E-H) and mean ± SD (I-K). *N* = 4; *n* = 2253 (controls in hydrogel channels), 642 (+GM6001 in hydrogel channels), 6465 (controls in seeding channels), and 5254 (+GM6001 in seeding channels).

**Figure S8.**
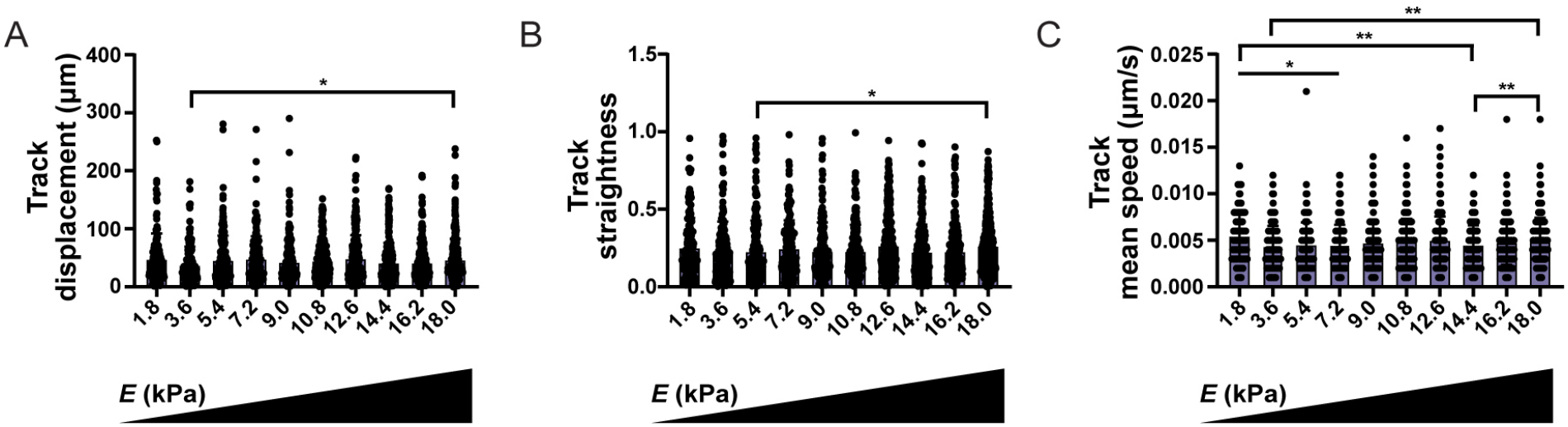
Migration dynamics of MDA-MB-231 cells across the stiffness gradient hydrogels. (A-C) Quantification of (A) track displacement, (B) track straightness, and (C) mean migration speed. Individual data points represent individual tracks. Statistical comparisons among stiffness regions were performed using the Kruskal-Wallis’s test, followed by Dunn’s multiple-comparisons test. Statistical significance is indicated as \**p* < 0.05, \*\**p* < 0.01, and \*\*\**p* < 0.001. *N* = 3*; n* = 2333.

**Figure S9.**
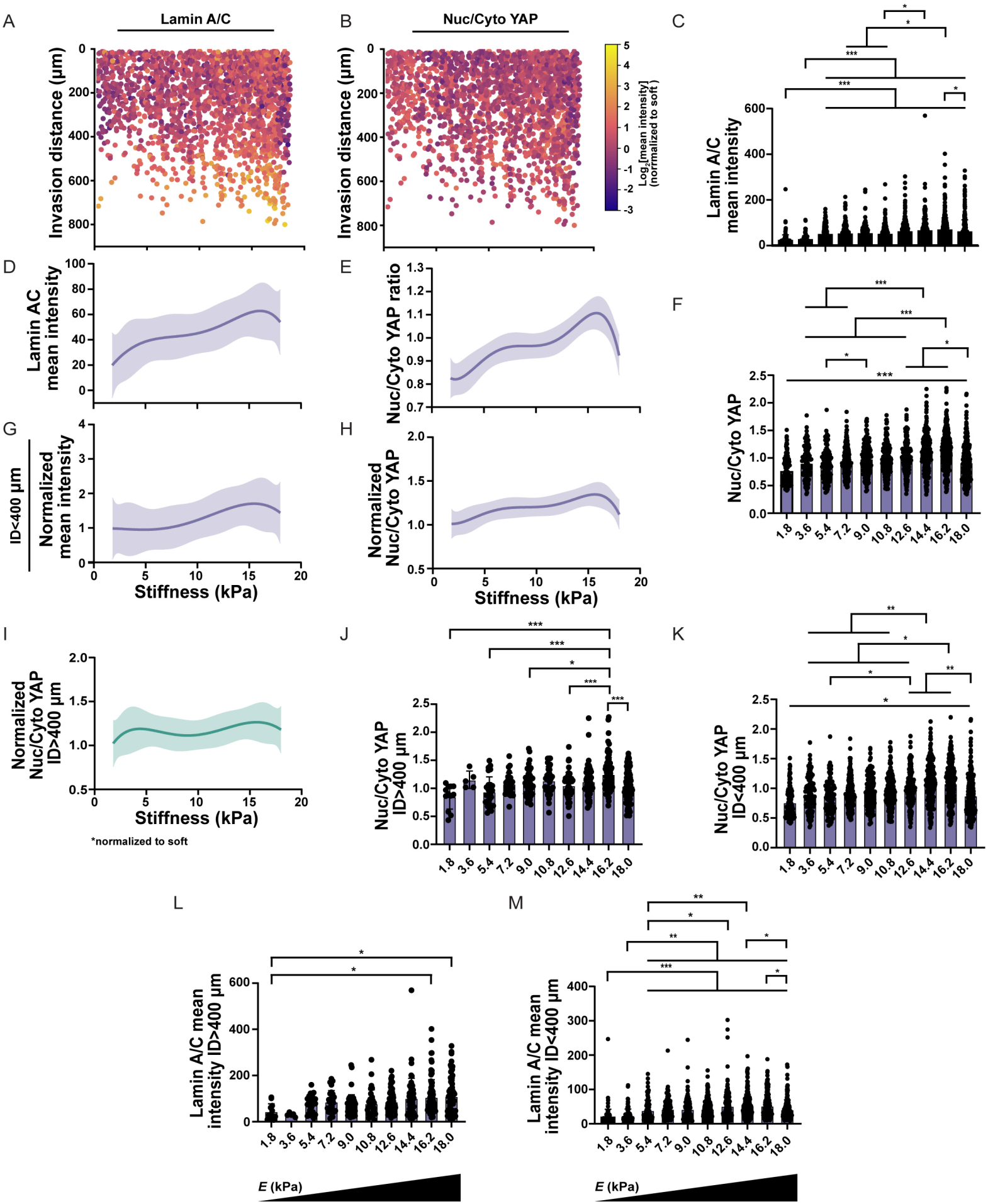
Spatial distribution of Mechanosensitive proteins Lamin A/C and YAP in MDA-MB-231 cells invading into GelMA stiffness gradient hydrogels. (A, B) Spatial distribution of (A) Lamin A/C mean fluorescence intensity and (B) nuclear-to-cytoplasmic YAP ratio across the stiffness gradient hydrogels as a function of invasion distance (ID). (C) Quantification of Lamin A/C mean fluorescence intensity for all analyzed cells, showing statistical differences among the stiffness groups. (D, E) Average (D) Lamin A/C mean fluorescence intensity and (E) nuclear-to-cytoplasmic YAP ratio as a function of local matrix stiffness. (F) Quantification of nuclear-to-cytoplasmic YAP ratio for all analyzed cells showing the statistical differences among the stiffness groups. (G-H) Normalized (G) Lamin A/C mean fluorescence intensity and (H) nuclear-to-cytoplasmic YAP ratio as a function of matrix stiffness for cells within ID < 400 μm. (I) Normalized nuclear-to-cytoplasmic YAP ratio as a function of matrix stiffness for cells within ID > 400 μm. (J, K) Quantification of nuclear-to-cytoplasmic YAP ratio across the stiffness gradient for cells within (J) ID > 400 μm and (K) ID < 400 μm, showing statistical differences in the stiffness groups. (L-M) Quantification of Lamin A/C for cells at (L) ID > 400 μm and (M) ID < 400 μm, showing statistical differences in the stiffness groups. Statistical comparisons among stiffness regions were performed using Kruskal-Wallis’s test, followed by Dunn’s multiple-comparisons test (C, F, L, M) and one-way ANOVA, followed by Tukey’s multiple-comparisons test (J, K). Statistical significance is indicated as \**p* < 0.05, \*\**p* < 0.01, and \*\*\**p* < 0.001. Individual data points represent single-cell measurements. Data are presented as the mean ± 95% CI (D, E, G-I) and mean ± SD (C, F, J-M). *N* = 3; *n* = 2089.

**Figure S10.**
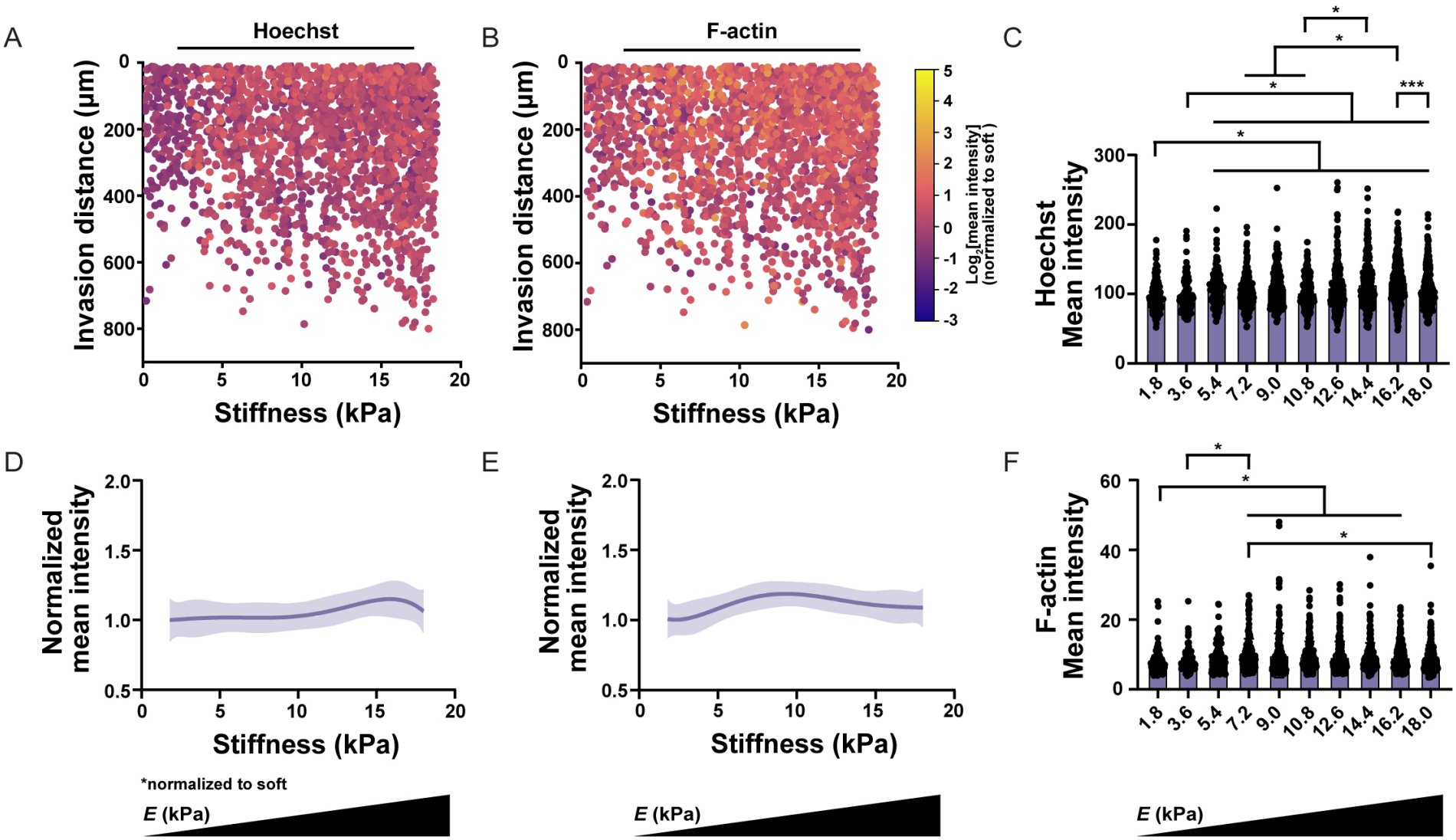
Spatial distribution of Hoechst and F-actin in MDA-MB-231 cells invading into GelMA stiffness gradient hydrogels. (A, B) Spatial distribution of single-cell mean fluorescence intensities of (A) Hoechst and (B) F-actin across the stiffness-gradient hydrogels as a function of invasion distance. (C, D) Quantification of Hoechst mean fluorescence intensity across the stiffness gradient showing (C) individual cell measurements and statistical difference between the stiffness groups and (D) mean intensities normalized to the softest region of the gradient. (E, F) Quantification of F-actin mean fluorescence intensity across the stiffness gradient, showing (E) mean intensities normalized to the softest region and (F) individual cell measurements with statistical differences between the stiffness groups. Statistical comparisons among stiffness regions were performed using Kruskal-Wallis’s test, followed by Dunn’s multiple-comparisons test. Statistical significance is indicated as \**p* < 0.05, \*\**p* < 0.01, and \*\*\**p* < 0.001. Individual data points represent single-cell measurements. Data are presented as the mean ± SD (C, F) and mean ± 95% CI (D, E). *N* = 3; *n* = 2089.

**Figure S11.**
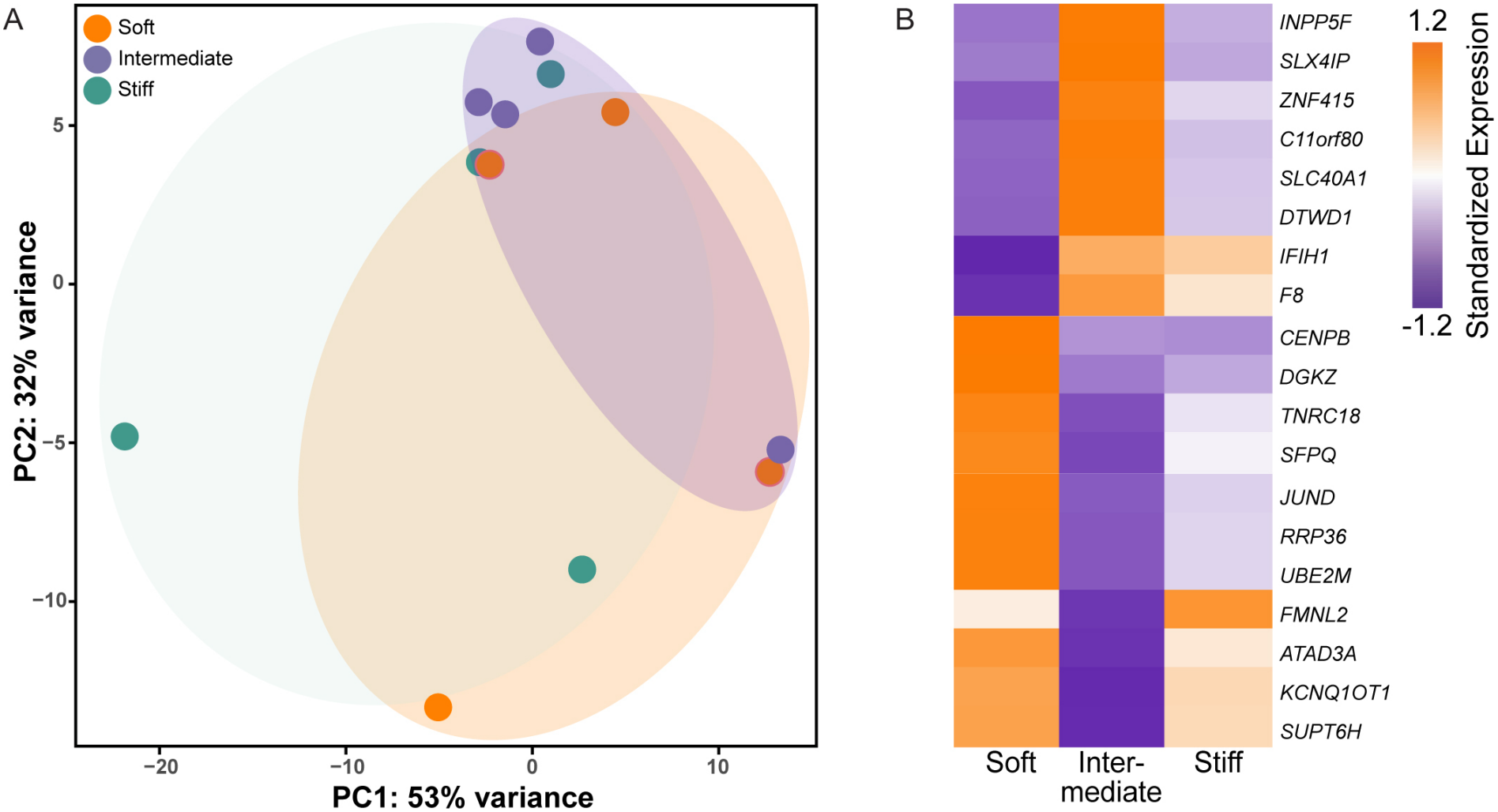
Principal component analysis (PCA) and differential gene expression profiling of MDA-MB-231 cells in GelMA hydrogels of varying stiffness. (A) PCA plot illustrating the global transcriptomic variations among cells in soft, intermediate, and stiff hydrogels. Each point represents an independent biological replicate, with colors indicating the different hydrogel stiffness conditions. (B) Heatmap showing the relative expression patterns of differentially expressed genes (DEGs) identified through pairwise comparisons between stiff versus soft, intermediate versus soft, and stiff versus intermediate hydrogel conditions. DEGs were defined using an adjusted *p*-value < 0.1 and an absolute log2 fold change ≥ 0.5. The color scale denotes normalized and scaled gene expression levels. *N* = 4 independent biological replicates per stiffness condition, with each replicate comprising pooled hydrogels from three devices.

**Figure S12.**
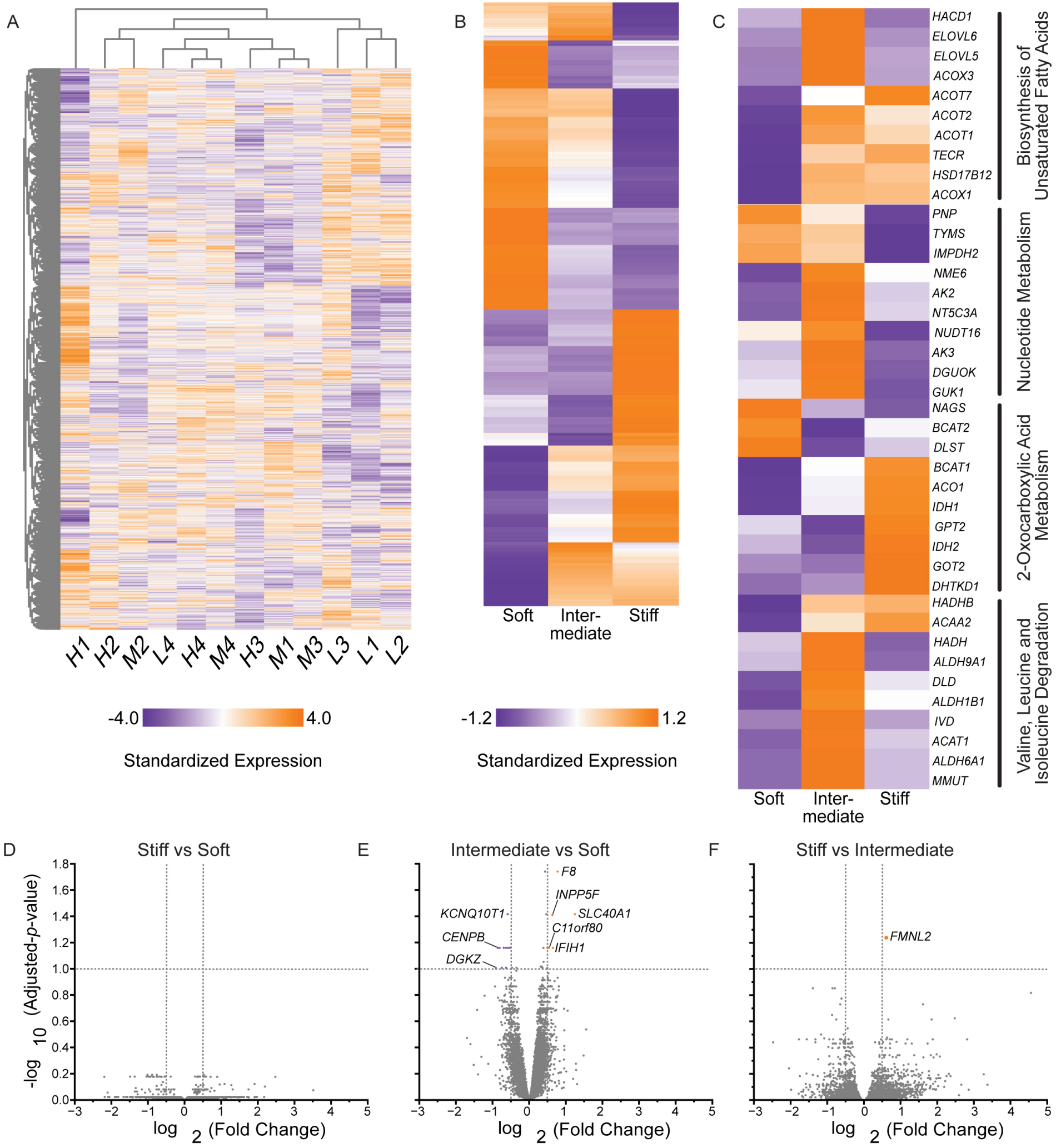
Matrix stiffness-associated transcriptomic alterations in MDA-MB-231 cells. (A) Heatmap showing hierarchical clustering of genome-wide gene expression profiles from MDA-MB-231 cells invading soft (3.36 kPa), intermediate (7.63 kPa), and stiff (14.75 kPa) GelMA hydrogels. Four independent biological replicates were analyzed per stiffness condition (*N* = 4), with each replicate comprising pooled hydrogels from three devices. (B) Heatmap showing mean gene expression profiles for each stiffness condition, highlighting differences in transcriptional patterns across the three uniform stiffness conditions. Color scales in (A) and (B) represent standardized gene expression levels. (C) Heatmap showing the standardized expression of selected genes associated with the biosynthesis of unsaturated fatty acids, nucleotide metabolism, 2-oxocarboxylic-acid metabolism, and valine, leucine, and isoleucine degradation across soft, intermediate, and stiff hydrogel conditions. (D-F) Volcano plots showing differential gene expression for (D) Stiff versus soft, (E) intermediate versus soft, and (F) Stiff versus intermediate hydrogel conditions.

**Figure S13.**
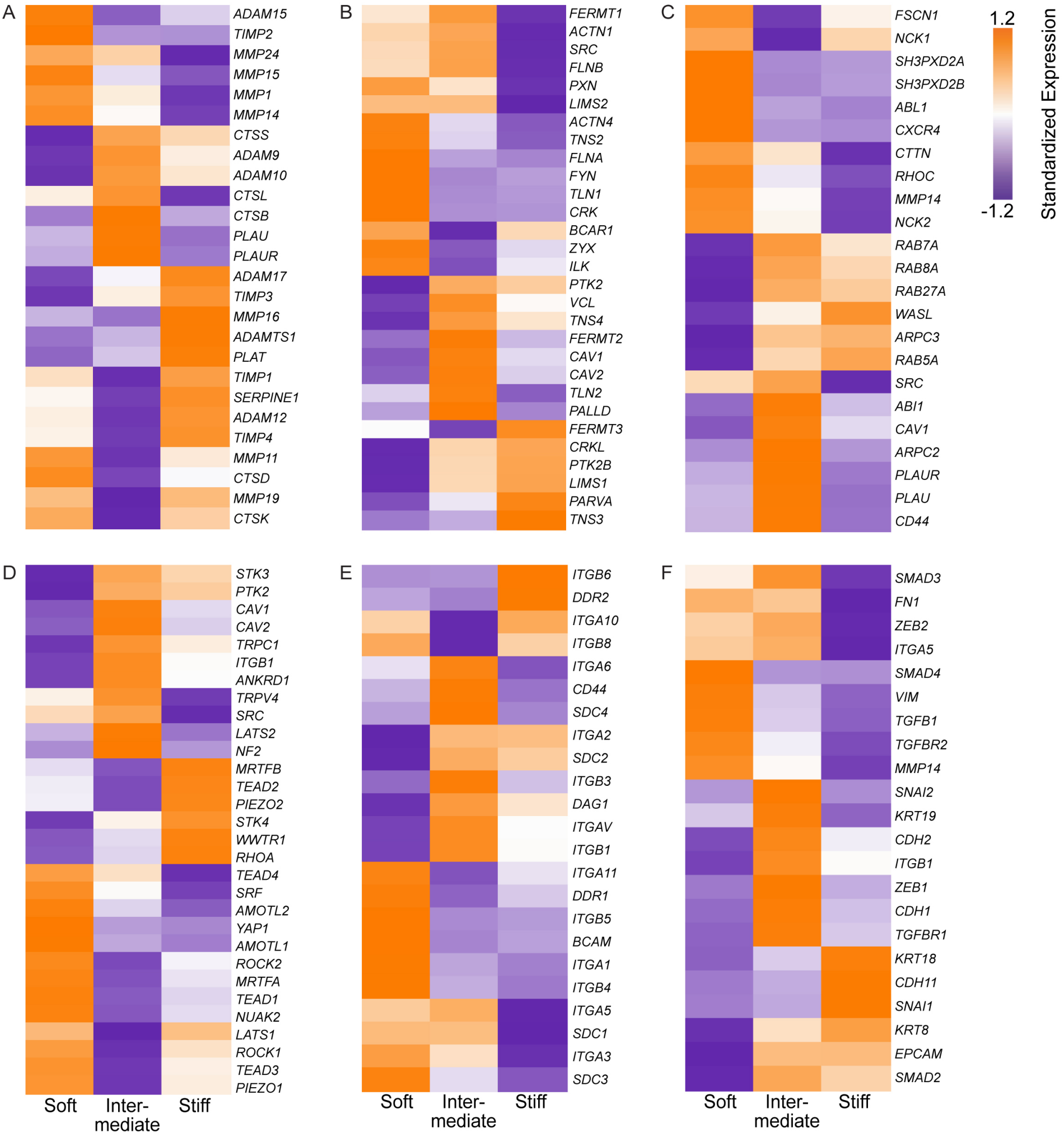
Expression profiles of genes associated with stiffness-dependent invasion in MDA-MB-231 cells. Heatmaps illustrating the relative expression patterns of genes involved in (A) ECM remodeling, (B) focal adhesion signaling, (C) invadopodia formation, (D) mechanotransduction, (E) integrin-mediated ECM interactions, and (F) epithelial-to-mesenchymal transition (EMT) in MDA-MB-231 cells within soft, intermediate, and stiff GelMA hydrogels. Color scale denotes normalized and scaled expression levels.

**Figure S14.**
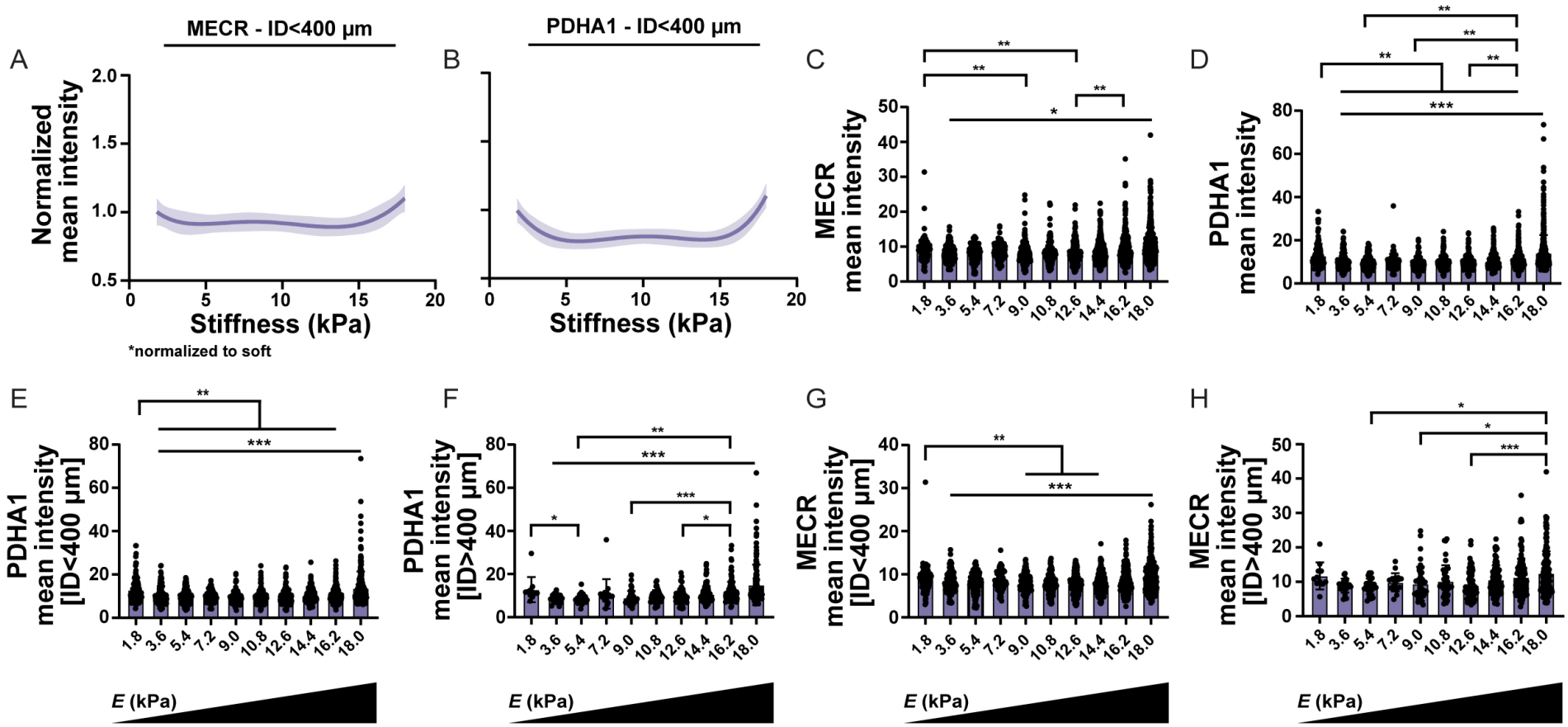
Spatial distribution of metabolic proteins MECR and PDHA1 in MDA-MB-231 cells invading into GelMA stiffness gradient hydrogels. (A, B) Normalized mean fluorescence intensity of (A) MECR and (B) PDHA1 as a function of matrix stiffness for cells within invasion distance (ID) < 400 µm. Fluorescent intensities were normalized to the corresponding values measured in the softest region of the stiffness gradient. (C, D) Quantification of (C) MECR, and (D) PDHA1 mean fluorescence intensity across the stiffness gradient. (E, F) PDHA1 mean fluorescence intensity for cells within (E) ID < 400 µm and (F) ID > 400 µm. (G, H) MECR mean fluorescence intensity for cells invading within (G) ID < 400 µm and (H) ID > 400 µm. Individual data points represent single-cell measurements. Statistical comparisons among stiffness regions were performed using the Kruskal-Wallis’s test, followed by Dunn’s multiple-comparisons test (C, D, F) and one-way ANOVA, followed by Tukey’s multiple-comparisons (E, G, H). Statistical significance is indicated as \**p* < 0.05, \*\**p* < 0.01, and \*\*\**p* < 0.001. *N* = 4; *n* = 2253.

**Table S1.** Pairwise statistical comparisons of nuclear-to-cytoplasmic YAP ratios and PDHA1 mean intensities across the GelMA stiffness gradient. The table summarizes statistically significant pairwise differences in nuclear-to-cytoplasmic YAP ratios and PDHA1 mean intensities among the stiffness groups. Statistical analyses were performed using biological replicate-level mean values calculated for each stiffness region rather than pooled individual single-cell measurements. Comparisons are presented for all analyzed MDA-MB-231 cells and for cells categorized by invasion distance (ID < 400 µm and ID > 400 µm). Only comparisons with *p* < 0.05 are shown.

| **Comparison, *E* (kPa)** | ***p*-value** | **Comparison, *E* (kPa)** | ***p*-value** |
|---|---|---|---|
| **Nuc/Cyto YAP across stiffness gradient** |  | 9 vs 18 | 0.0024 |
| 1.8 vs 14.4 | 0.0258 | 10.8 vs 18 | 0.0077 |
| 1.8 vs 16.2 | 0.0023 | 12.6 vs 18 | 0.0108 |
| 3.6 vs 16.2 | 0.0198 | 14.4 vs 18 | 0.0160 |
| 5.4 vs 16.2 | 0.0291 | **PDHA1: ID < 400 µm** |  |
| **Nuc/Cyto YAP: ID < 400 µm** |  | 5.4 vs 18 | 0.0379 |
| 1.8 vs 14.4 | 0.0257 | 9 vs 18 | 0.0305 |
| 1.8 vs 16.2 | 0.0092 | **PDHA1: ID > 400 µm** |  |
| **Nuc/Cyto YAP: ID > 400 µm** |  | 3.6 vs 18 | 0.0020 |
| 1.8 vs 16.2 | 0.0361 | 5.4 vs 18 | 0.0010 |
| **PDHA1 across stiffness gradient** |  | 9 vs 18 | 0.0015 |
| 3.6 vs 18 | 0.0082 | 10.8 vs 18 | 0.0105 |
| 5.4 vs 18 | 0.0027 | 12.6 vs 18 | 0.0037 |
| 7.2 vs 18 | 0.0221 | 14.4 vs 18 | 0.0496 |

